# A genome-scale CRISPRi library for *Nakaseomyces glabratus* enables parallel competitive growth screens

**DOI:** 10.64898/2026.11.28.769875

**Authors:** Thijs de Vroet, Xinyi Yang, Sonja Billerbeck

## Abstract

*Nakaseomyces glabratus* is a leading cause of candidaemia and a priority pathogen which has acquired resistance to all major antifungal classes; therefore, new antifungals against it are urgently needed. However, no genetic tools exist to systematically study all genes, including essential ones, in this species. Here we present, to our knowledge, the first genome-scale CRISPRi library for *N. glabratus*. To design it we generated ATAC-seq data, and identified the most frequent transcription start site (fTSS) for 94% of ORFs. Using a mixed-effects random forest model of sgRNA efficacy, we designed up to five guides per gene, prioritising the region 0 to -200 bp upstream of the fTSS, plus guides 0 to 300 bp downstream. The cloned library comprises 23839 sgRNAs targeting 5,162 ORFs (97.6% of reported ORFs). Sequencing-informed repooling improved library evenness (Gini coefficient 0.672 to 0.600). We demonstrate the utility of the library through parallel competitive growth screens in small-scale turbidostats, investigating the selective pressure imposed by the killer toxin YT481, produced by our *Wickerhamomyces anomalus* isolate (yAMV481). We found that genes involved in cell wall composition, particularly those associated with the mannoprotein and glucan layers, influence susceptibility and resistance to the killer toxin. Notably, knockdown of *N. glabratus* orthologs of the *S. cerevisiae* genes *EXG1*, *KNH1*, *KRE9*, and *KRE1* mirrored phenotypes seen with the β-1,6-glucan-targeting K1 toxin, suggesting β-1,6-glucan is involved in YT481 activity. Furthermore, we found that knockdown of genes involved in vesicle trafficking conferred resistance to the killer toxin. Together, this work establishes a genome-scale CRISPRi resource for *N. glabratus* and demonstrates its application in parallel functional genomic screens.

## INTRODUCTION

There is an urgent need for novel antifungals as pathogenic fungi pose a threat to human health, agriculture and wildlife^1,2^. Pathogenic fungi kill an excess of 1.5 million people each year and cause 20% of worldwide perennial yield losses^3^. To combat fungal diseases, organic and inorganic antifungals are employed. However, due to their high reproduction rate and genome plasticity, fungi evolve rapidly and are able to acquire resistance to antifungals. Fungal resistance to all major antifungals has been observed, with resistant fungi spreading quickly due to globalisation^4^.

One of these fungi is the opportunistic pathogen *Nakaseomyces glabratus,* formerly known as *Candida glabrata*^5^. *N. glabratus* is the second most common causative agent of candidaemia worldwide and has been classified as a priority pathogen^6^. Several factors contribute to its pathogenicity. First, *N. glabratus* is able to adhere to various surfaces, both biotic and abiotic, thus residing within humans (primarily in the gastrointestinal and vaginal tracts as well as the oral cavity^7,8^ and on hospital equipment^9,10^. Furthermore, *N. glabratus* is able to overcome nutrient limitation^11^ and survive in macrophages^12,13^ after infecting humans. Finally, it can form a biofilm in both acidic and neutral conditions^14,15^. Besides its pathogenicity, *N. glabratus* is used to produce pyruvate^16,17^ and studies have shown that it can also be used to produce L-malate^18^, Bioethanol^19^, Acetoin^20^, Fumarate^21^, Isobutanol^22^ and Diacetyl^23^.

Resistance to common antifungal compounds such as azoles, polyenes and echinocandins has been observed in *N. glabratus*^24–28^. Resistance mechanisms include overexpression of ABC transporters^29,30^ (azole resistance), decreased cell surface hydrophobicity during biofilm formation (azole resistance)^31^ and alterations to lipid metabolism (polyene and azole resistance)^32,33^. Additionally, mutations of genes encoding drug targets lead to resistance, e.g. *FKS1* and *FKS2,* which encode the membrane protein β-1,3-D-glucan synthase targeted by echinocandins^34,35^. Therefore, antifungals with a novel mode of action are needed.

Yeast killer toxins are a promising class of novel antifungals and *N. glabratus* is notably sensitive to them^36^. These are proteins produced by yeast which are able to inhibit the growth of other yeasts through a variety of mechanisms, such as pore-forming^37^, inhibition of cell wall synthesis^38^, inhibition of DNA synthesis^39^, and cleavage of tRNA^40,41^. Because of their diverse activity, they’ve received attention as targets for SynBio engineering^42,43^. Prior work in our lab identified over 10 yeast isolates that produce yeast killer toxins which inhibit the growth of *N. glabratus*^44^. To develop these toxins into antifungals, it is essential to know their mode of action.

A strong indication of an antifungal’s mode of action is the genes that modulate sensitivity or resistance to it^25,45^. Deletion collections and the HERMES transposon system are available for genetic interrogation of *N. glabratus* and have been used to study antifungal modes of action. However, they do not allow systematic screening of essential genes, as successful disruption of these genes results in non-viable cells^45,46^. As some toxins target essential processes, these genes may be crucial for their characterisation.

This limitation can be overcome by the CRISPR interference (CRISPRi) system, which facilitates gene repression through binding of the deactivated Cas9 (dCas9) complex to DNA regions of interest. Once bound, the dCas9 interferes with transcriptional elongation or initiation, reducing gene expression^47^. When fused with an effector domain such as the MXi domain, the dCas9 complex can recruit the cellular machinery to alter chromatin state and thus redefine the transcriptional landscape^48,49^. Because CRISPRi represses a gene rather than fully disrupting it, it can be used to study essential genes. Activity of the CRISPRi system is programmable through the use of a single guide RNA (sgRNA) which targets the region close to the most frequent transcription start site (fTSS) of a gene of interest. This technique can be scaled to target any gene in a cell as long as a spacer sequence is available in its targeting region^50^.

Strains expressing sgRNAs targeting different genes in an organism can be screened simultaneously by combining them into a library and tracking the growth profile of the library under a selective pressure^51–55^. This technique, often referred to as CRISPRi competitive growth or depletion screening, has been used successfully in mammalian cells and microorganisms to identify genes involved in a variety of processes such as acid stress and drug sensitivity^51–55^. Performing these screens in automatable turbidostats removes the need for manual serial passaging and allows them to be run in parallel^56^. Combining CRISPRi competitive growth screens with small-scale turbidostats therefore allows toxins to be characterised side by side, and their sgRNA enrichment and depletion profiles to be compared to distinguish modes of action.

To realise this approach in *N. glabratus*, we created the first genome-scale CRISPRi library for this species using the CRISPRi system established by Billerbeck *et al.*^57^. As a proof of concept for growth screening, we used the library to characterise the activity of toxin YT481, produced by our in-house *Wickerhamomyces anomalus* isolate (yAMV481), in small-scale turbidostats. To demonstrate the platform’s capacity for parallel screening, we simultaneously performed three independent replicate screens across six turbidostats. This platform could be extended to the remaining toxins and to other selective pressures.

## RESULTS

### Design of the library

Building on the CRISPRi system previously created by Billerbeck et al.^57^, we set out to create the first genome-scale CRISPRi library of the opportunistic pathogen *Nakaseomyces glabratus*. This library was designed to facilitate parallelisable competitive growth screens in small-scale turbidostats (**Fig. 1A).** To maximise the likelihood of each gene targeted being successfully repressed, we mapped characteristics of our in-house isolate that have previously been reported to influence sgRNA efficacy, such as distance to the most frequent transcription start site, chromatin state, and sgRNA composition **(Fig. 1B)**. Using this knowledge, we set out to design 5 sgRNAs targeting each ORF in *N. glabratus* ATCC 2001 ΔHTL.

**Fig. 1.**
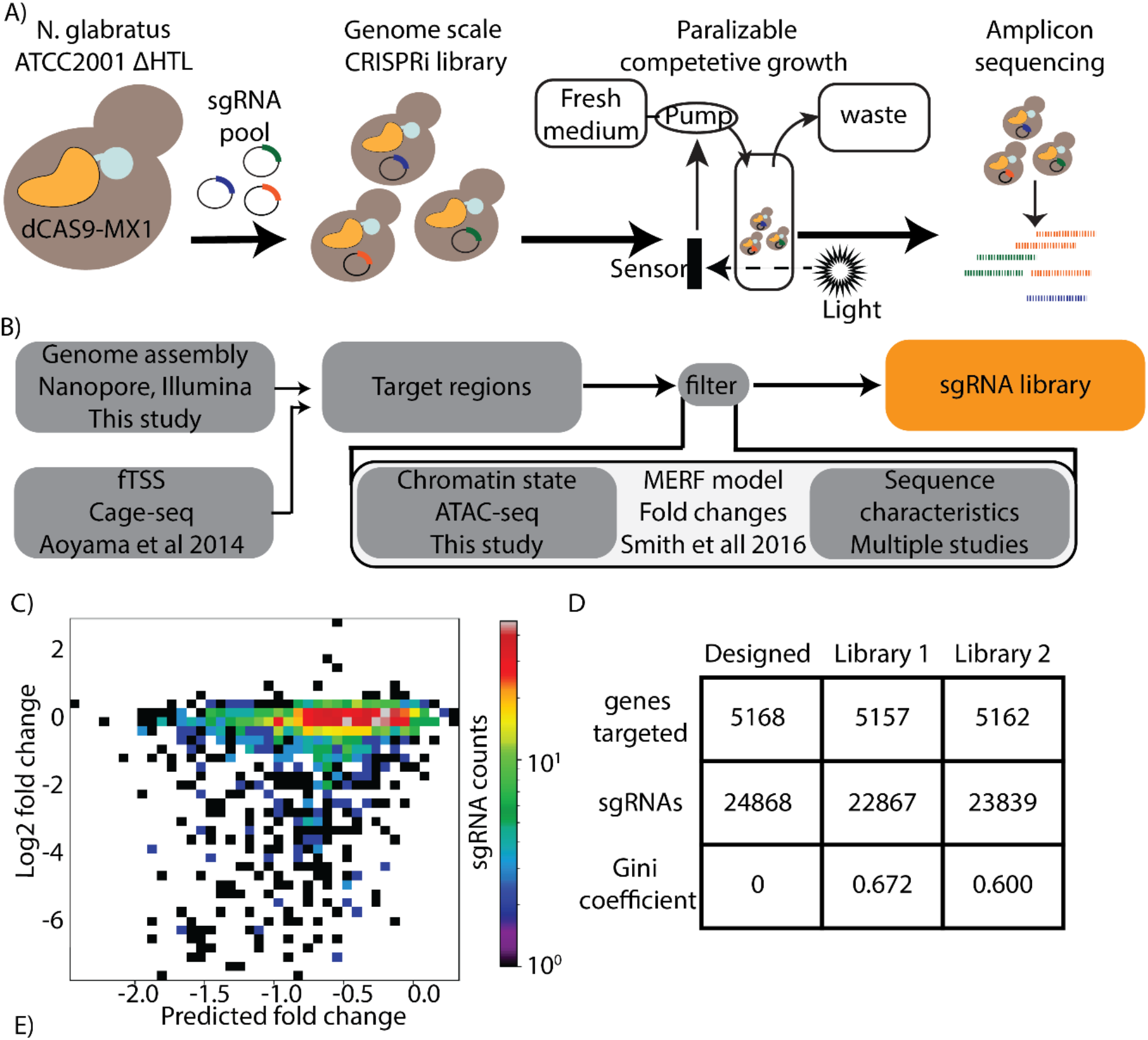
Library design and cloning. **A.** The pooled genome-scale *N.glabratus* CRISPRi library created in this study can be used in small-scale turbidostats in competitive growth screens. The populations of sgRNAs targeting different genes can be monitored throughout the screen by using amplicon sequencing. **B.** Flow chart of data (grey boxes) used to design the sgRNA library (orange box). The data source used to determine relevant sgRNA features is listed below each parameter. Data were generated within this study unless otherwise stated (The most frequent transcription start site (fTSS)^63^ and fold changes of sgRNAs targeting essential genes in *S. cerevisiae*^59^ were taken from previous studies). Detailed information is listed in **supplementary notes 1-4**. **C.** Predictions of the mixed-effect random forest model used to design sgRNAs (x-axis) against *S. cerevisiae fold* changes (y-axis). sgRNA populations are marked by colour on a logarithmic scale (lower limit 1, upper limit 40). **D.** Composition and Gini coefficient of the designed and cloned libraries.

sgRNA targeting is primarily determined by sequence homology; therefore, we first needed to confirm the genome sequence of our *N. glabratus* ATCC 2001 ΔHTL since mismatches would ruin guide design. To this end, we sequenced our in-house isolate of *N. glabratus* ATCC 2001 ΔHTL using nanopore and Illumina sequencing (**Fig. S1).** Our assembly covered 5266 of the 5293 ORFs reported in *N. glabratus^58^*with 5178 ORFs having 100% identical sequences and 4674 ORFs having identical sequences in the 1000 bp surrounding them as well. Therefore, we determined the assembly would be sufficiently complete for sgRNA design and off-target mapping. Detailed analysis of the assembly is described under **Supplementary Note 1.** With the genome confirmed, we next defined where to target each ORF.

Previous CRISPRi screens in other yeasts revealed that the optimal region to target is within -200 to 0 bp upstream relative to the most frequent transcription start site (fTSS) of an ORF^59–62^. To identify the position of the most frequent transcription start site for each ORF, we used CAGE-seq data published by Aoyama et al.^63^. This dataset was previously used to identify the most distant transcription start site of each ORF of *N. glabratus* ATCC 2001, the strain which was used to create our in-house isolate. By remapping the CAGE-seq data to the genome of *N. glabratus* ATCC 2001, we were able to identify the fTSS for 94% of ORFs based on read density (**Supplementary note 2, Fig. S2).** Because the ORFs in our assembly were located in the same positions as those in *N. glabratus* ATCC 2001, we used the identified fTSS to identify targeting regions in our isolate (**Fig. 1B)**. Due to the high frequency (47%) of fTSS sites within the first 50 bp upstream to ATG, we used this as a default distance for unknown fTSS. To accommodate ORFs without PAM sites in the optimal targeting region, we included a suboptimal sgRNA design region (0-300 bp downstream of the fTSS) based on mammalian CRISPRi fTSS^64^. Although this region sits outside of the optimal targeting region, there is still a chance that sgRNAs targeting this region effectively repress gene activity. For 98.1% of mapped ORFs, at least one candidate sgRNA without predicted off-targets was found, with an average of 16.6 guides per ORF **(Fig. 1B)**. This result indicated that sufficient potential sgRNAs were available for most ORFs, enabling selection of the 5 most potent ones.

To determine which factors to use when selecting sgRNAs, we used a previously published dataset^59^ containing fold changes of sgRNAs targeting essential genes of *S. cerevisiae*. Because successful inhibition of an essential gene impairs growth and *S. cerevisiae* is the most closely related organism with a CRISPRi system, we used these fold changes as a proxy for sgRNA efficacy **(Fig. 1B) (Supplementary note 3)**. Measuring the correlation between fold changes previously led to the identification of the fTSS distance (ρ = -0.31), chromatin state (ρ = -0.21) and sgRNA folding energy (ρ = -0.13) as predictors of sgRNA efficacy^65^. To see if sequence-based predictors could be used to select sgRNAs, we predicted the efficacy of sgRNAs in this dataset using widely used predictors, SSC^66^ (Spearman’s ρ = 0.21; **Fig. S3A, i**) and Rule Set 2^67^ (Spearman’s ρ = 0.12; **Fig. S3A, ii**). As the SSC score is around the same strength as other predictive factors, it was used as an additional guide characteristic. Overall, no single factor was strongly predictive; therefore, we chose to combine them instead of choosing a single one.

To weigh the different sgRNA characteristics into a single predictive factor, we trained a mixed-effects random forest (MERF)^68^ regressor on the Smith et al. dataset^59^. The model used sequence features (including the SSC score) and chromatin state as predictors, and modelled the maximum fold change of each gene as the underlying cluster (random-effect) structure. When evaluated on held-out data, the model reached a Spearman correlation of ρ ≈ 0.38 (**Fig. S3B, i**) when cluster information was available and ρ = 0.26 when it was not (**Fig. 1C, Fig. S3B, ii**). As no fold change information is available a priori, the predictive power of the model (ρ = 0.26) is only a small improvement over the SSC score alone or the previously reported correlation with nucleosome occupancy^65^. The model predictions were driven mainly by these two factors, the SSC score and nucleosome occupancy (**Fig. S3C**). Neither feature outperformed distance to the transcription start site (|ρ| = 0.31)^65^; however, incorporating this distance did not improve the predictive power of the model. Despite its limited predictive power, the model served as the best selector for guides targeting regions where distance to the fTSS would already be optimised. Therefore, we used it to predict the effectiveness of our candidate sgRNAs.

As the model’s predictions partly relied on nucleosome occupancy, we used ATAC-Seq (Assay for Transposase-Accessible Chromatin sequencing), the same technique used for the Smith et al. dataset^69^. To determine the nucleosome occupancy of *N. glabratus* ATCC 2001 ΔHTL. This produced a read density map of the genomic regions, where higher read density reflects more accessible potential sgRNA target sites **(Supplementary note 4, Fig. S4).** For each sgRNA, normalised nucleosome occupancy was calculated and combined with sequence characteristics as input features for the MERF model. The MERF model was then used to assign effectiveness scores to the potential sgRNAs, thus facilitating effectiveness-based selection.

To pick sgRNAs, we used a guide-selection algorithm that picks sgRNAs based on the position they target and their predicted effectiveness **(Supplementary note 5, Fig. S5).** The selection algorithm prioritises the design of sgRNAs in the optimal targeting region (-200 to 0 bp), first choosing the sgRNAs at the beginning and end of this region to maximise spacing and subsequently selecting the highest-scoring guides. For genes where 5 sgRNAs could be designed in the optimal targeting region, we picked one predicted non-effective guide to increase guide diversity. We additionally used the model to filter out the predicted 13% least effective guides, losing only 5% of sgRNAs targeting the optimal region. Five guides were selected in the optimal targeting region for 40% of ORFs. For the remaining ORFs, guides were also picked from the suboptimal targeting region, with 90% of all ORFs receiving 5 guides and 520 ORFs receiving an average of three guides. The final designed library consisted of 24,868 guides targeting 5,168 ORFs **(Fig. 1D),** enabling genome-scale genetic interrogation of *N. glabratus.* To create the library, the sgRNA spacers were ordered as two oligopools, which were then used to clone the CRISPRi library.

### Cloning the CRISPRi library

After finalising the sgRNA design, we cloned the two oligopools (Oligo-pool 1 =12885 guides, Oligo-pool 2 =11983 guides) using our pooled cloning method^70^ (Fig. 1D). To inform our cloning strategy, we used the GLUE web tool^71^ to calculate the number of colonies needed to have a 95% chance of having a complete library in E. coli for both pools (Pool 1 = 1.602 × 10⁵, Pool 2 = 1.481 × 10⁵) and to capture at least 95% of variants in *N. glabratus* (Pool 1 = 3.86 × 10⁴, Pool 2 = 3.59 × 10⁴). Because a single transformation could not reach these numbers, we generated separate double-stranded oligo subpools for Oligo-pool 1 (16 subpools) and Oligo-pool 2 (8 subpools). Each subpool was used in a separate Golden Gate reaction and cloned into a separate *E. coli* stock. Plasmids were harvested from each stock, and each plasmid pool was transformed four times into our *N. glabratus* chassis strain carrying the dCas9 plasmid. To avoid fitness-driven enrichment, transformants were recovered on solid medium rather than in liquid culture, and each transformation was harvested by scraping the colonies from the plate. Scraped transformants were then combined into yeast subpools, each representing one double-stranded subpool.

The complete cloning workflow, including colony counts, is shown in **Fig. S6.** Oligo-pool 1 was cloned via 16 subpools and yielded 170,352 *E. coli* and 46,000 yeast colonies; Oligo-pool 2 was cloned via 8 subpools and yielded 140,784 E.coli and 98,000 yeast colonies. All colony counts exceeded their thresholds except for Pool 2 in *E. coli* (falling ∼7,300 colonies short), for which GLUE still estimated a 92% chance of a complete library at this count. We considered this sufficient and proceeded to harvest the colonies and mix the subpools **(Supplementary note 6, Fig. S7A).**

To assemble the complete library and yeast subpools, we first mixed all transformants in a subpool proportional to their plate colony count to correct for colony-size differences **(Fig. S7B, C)**. For each subpool, we froze half the volume as a glycerol stock and used the remaining mixed colonies to create our library. We created Library 1 by mixing the subpools in proportion to the colony counts of the plates they came from **(Supplementary Note 6)** and sequenced its composition in some preliminary screens. Across all samples combined, we detected 91.9% of the designed oligos in these screens. However, we could not detect more than 79% of the designed sgRNAs at the start of the screens in individual samples at our chosen sequencing depth of ∼3 million reads, so roughly one fifth of the library was missing from our analysis for each sample.

Because each transformation captures only a random subset of the available variants, every subpool has its own biased distribution, so inequality arises intrinsically in pooled library cloning. We hypothesised that this inequality, with a small number of over-represented variants taking up a large share of the cells and sequencing reads available in our screens, explained the missing sgRNAs **(Fig. S7C).** To measure it, we calculated the Gini coefficient (0 = perfectly even), which was 0.672 for Library 1, confirming a considerable imbalance, with the top 1% of sgRNAs using 9.74% of sequencing space. To reduce it, we regrew the subpools, sequenced their composition and considered the mixing as an optimisation problem, calculating ratios at which over-represented guides in one subpool are balanced by the others **(Supplementary Notes 6 and 7; Fig. S7D-F, S8, S9).** We then repooled the subpools at these ratios to create Library 2.

Library 2 had a Gini coefficient of 0.600, and 93.6% of designed sgRNAs were detected in a single sample **(Fig. 1D, S7E, F).** The top 1% of reads used 7.59% of sequencing space. Across all screen samples, we detected 95.8% of oligos, compared with 91.9% for Library 1. To estimate how much the calculated ratios contributed, we combined the subpool sequencing data in silico at a 1:1 ratio (theoretical Gini coefficient 0.690) and at the calculated optimal ratios (theoretical Gini coefficient 0.598) **(Fig. S7E, F),** confirming informed repooling reduced inequality. Library 2 was very close to the theoretical optimum reachable without re-transforming, and only 2% of guides present were not detected across all our samples; therefore, we decided to use this library for all our subsequent screens. Based on this, we recommend storing separate cloning pools as glycerol stocks instead of using all biomass to create pooled libraries. This enables sequencing of the subpools, which provides a realistic estimation of the evenness that can be achieved through re-mixing.

### Benchmarking competitive growth screens

To understand the effect of our selective pressure on the CRISPRi library, we first set out to understand how the library behaves without selective pressure. Because the library is non-inducible, we expected an intrinsic genetic drift of sgRNAs targeting essential genes, as their repression would lead to a fitness deficit. Because inducible promoters are unavailable for most non-model organisms, this drift is a general challenge for CRISPRi screens in these species. Additionally, we wanted to understand what noise would be introduced by our methodology **(Fig. 2A)** to distinguish sgRNAs that are enriched or depleted because of true fitness effects from those that reflect method artefacts. We hypothesised that sgRNAs targeting essential genes would be depleted from the library over time in the absence of additional selective pressure because of the fitness deficit caused by repression of these genes. To benchmark our sgRNA enrichment and depletion profiles, we used the essentiality scores for *N. glabratus* ORFs previously determined by Gale et al.^46^ from Hermes transposon mutagenesis.

**Fig. 2.**
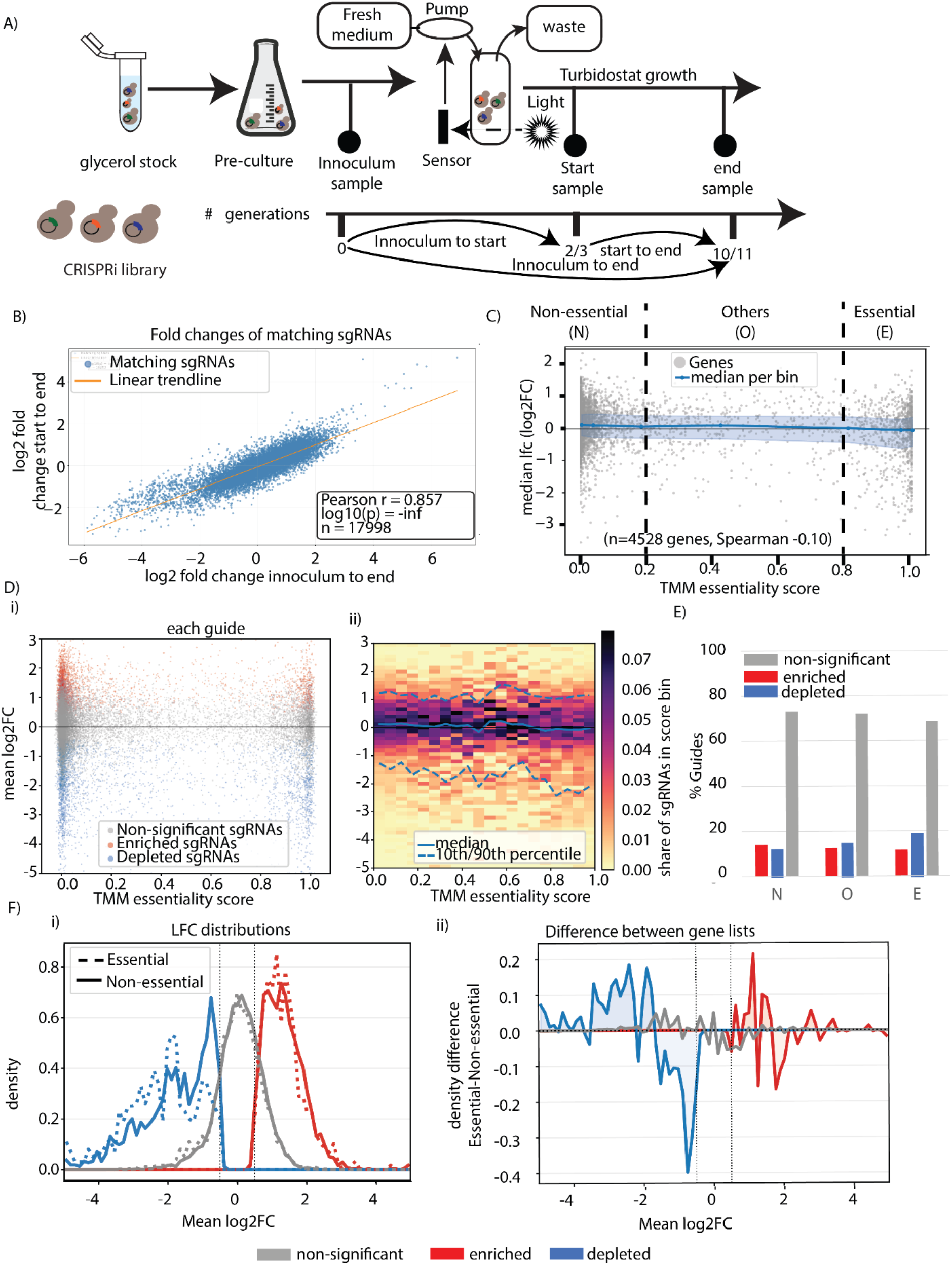
**A.** Experimental workflow of competitive growth screens. Precultures were inoculated from glycerol stock and grown for 8-10 hours. Precultures were used to inoculate turbidostats (either with or without a toxin); the remaining pre-culture was used for plasmid extraction and sequencing. Cultures were subsequently grown in turbidostats, and the waste flow-through of the first two generations was used for sequencing. Cultures were subsequently left to grow while being diluted in turbidostats for 10 generations. Samples were left to grow until stationary phase, and the resulting overgrown culture was used for sequencing. **B.** sgRNA fold changes of guides when comparing generation 2 versus end (x-axis) and inoculum versus end (y-axis). Individual sgRNAs are shown as blue dots, with an orange trendline showing the linear relation between the fold changes.**C.** Median fold changes of genes (y-axis) vs essentiality scores (x-axis) taken from Gale et al^46^. Genes were classified as non-essential (essentiality score below 0.2 (N), essential (essentiality score above 0.8 (E) or other (O). Genes falling in between were used to represent average gene composition. **D. i.** Log2 fold changes of sgRNAs (y-axis) plotted against the essentiality score of their target gene (x-axis). sgRNAs that are significantly enriched (red) or depleted (blue) are highlighted. **ii.** Population distribution of sgRNAs within score bins (x-axis). The share of sgRNAs in a bin occupying a certain fold change is signified by tile colour. The median fold change of sgRNAs in each bin is depicted as a line, with dashed lines showing the 10th and 90th percentile. **E.** % of sgRNAs whose fold change was classified as significantly enriched (red), depleted (blue) or non-significant targeting nonessential (N), other (O) or essential (E) genes, as defined under **C**. Percentages are shown for timepoint comparisons between samples shown in A. **F. i.** Distribution of log2 fold changes for sgRNAs targeting non-essential (line) or essential (dashed line) genes. The density of sgRNAs (y-axis) with a certain fold change (x-axis) within guides that have been marked as significantly enriched (red), depleted (blue), or non-significant. **ii.** Differences in density for each of the three groups (enriched, depleted, and non-significant) between sgRNAs targeting essential genes and sgRNAs targeting non-essential genes.

To test this, we analysed the behaviour of our Library 2 in 5 water control screens (3 taken from the YT481 screens and 2 grown separately).

The library was grown from glycerol stocks and used to inoculate turbidostats. Samples were taken prior to inoculation, after 2 generations of competitive growth in turbidostats and after 10 generations of turbidostat growth with outgrowth to stationary phase **(Fig. 2A)**. Fold changes for each sgRNA were greater when comparing inoculum with end samples than when comparing only the final 8 generations of competitive growth (**Fig. 2B);** therefore, we used these fold changes to check enrichment and depletion of sgRNAs. We found a weak correlation (Pearson r =-0.1) between gene essentiality score and the median fold change of the sgRNAs targeting these genes (**Fig. 2C)**. Because we expected only a fraction of sgRNAs per gene to be effective, which would dilute gene-level medians, we examined individual sgRNAs. To keep track of gene essentiality, we defined three reference gene sets by essentiality score: nonessential (<0.2), essential (>0.8), and other (0.2-0.8).

Most sgRNAs were neither enriched nor depleted in any set, and median fold changes were close to zero throughout (**Fig. 2D, i and ii**). The 90th percentile stayed around 1 log2-fold enrichment in all categories, whereas the 10th percentile fell from 1-fold to 2-fold depletion with increasing essentiality score (**Fig. 2D, ii**). Accordingly, sgRNAs targeting essential genes were depleted more often, and enriched less often, than those targeting the other two sets (**Fig. 2E**). These results indicate a relation between the genes targeted (essential/nonessential) and the fate of the sgRNAs. However, significantly enriched sgRNAs in the essential set and significantly depleted sgRNAs in the nonessential set show that essentiality alone does not explain all abundance changes.

We treated the nonessential set as an estimate of method noise and compared the distribution of fold changes between the essential and nonessential sets (**Fig. 2F, i and ii**). Because the sets differ in size, distributions were compared as relative densities rather than absolute sgRNA numbers. Among significantly enriched sgRNAs, those targeting essential genes made up a smaller proportion of their set and showed weaker enrichment than those targeting nonessential genes. Conversely, among significantly depleted sgRNAs, those targeting essential genes made up a larger proportion of their set and showed stronger depletion. This suggests that noise mostly produces small changes, whereas true fitness effects are larger. To retain sgRNAs more likely to reflect real fitness effects, we set the fold-change thresholds at the points where the density difference between the essential and nonessential sets crossed zero (**Fig. 2F, ii**), which gave log2 fold-change thresholds of -2 for depletion and 1 for enrichment (**Methods**).

### Screen against crude lysate yAMV481 (short yeast toxin YT481) with antifungal activity of strain

We used the CRISPRI library to investigate the mode of action of a crude toxin preparation secreted by a *Wickerhamomyces anomalus* (yAMV481) strain in our lab. To investigate killing activity, we grew our YT481-producing *W. anomalus* strain (yAMV481) and concentrated its supernatant (50x) using 3 kDa filters. Toxin activity was assessed in microtiter plate growth assays using *N. glabratus* ATCC 2001 ΔHTL. At 5x supernatant concentration, the pooled supernatant inhibited growth by 50%, so we used this concentration (1× MIC₅₀) of toxin-containing supernatant as toxin in the screen. As the stability of the toxin had not been characterised, the medium for all three replicate growth experiments was prepared in a single batch, and all six turbidostats (3x toxin, 3x control) were inoculated on the same day. The CRISPRi library was grown overnight in triplicate to prepare the inoculum, which was used to seed turbidostats containing growth medium with or without toxin-containing supernatant at 1× MIC₅₀. Library composition was determined in the inoculum, after 2 generations, and after 10 generations to outgrowth in the turbidostat (**Fig. 3A**). Principal component analysis (PCA) of library composition under both conditions showed that 40% (PCA1) of the variance between samples was explained by the number of generations since inoculation. Libraries sampled after 2 generations clustered close to the inoculum, whereas those grown for 10 generations and outgrowth, with or without toxin, clustered further away.

**Fig. 3:**
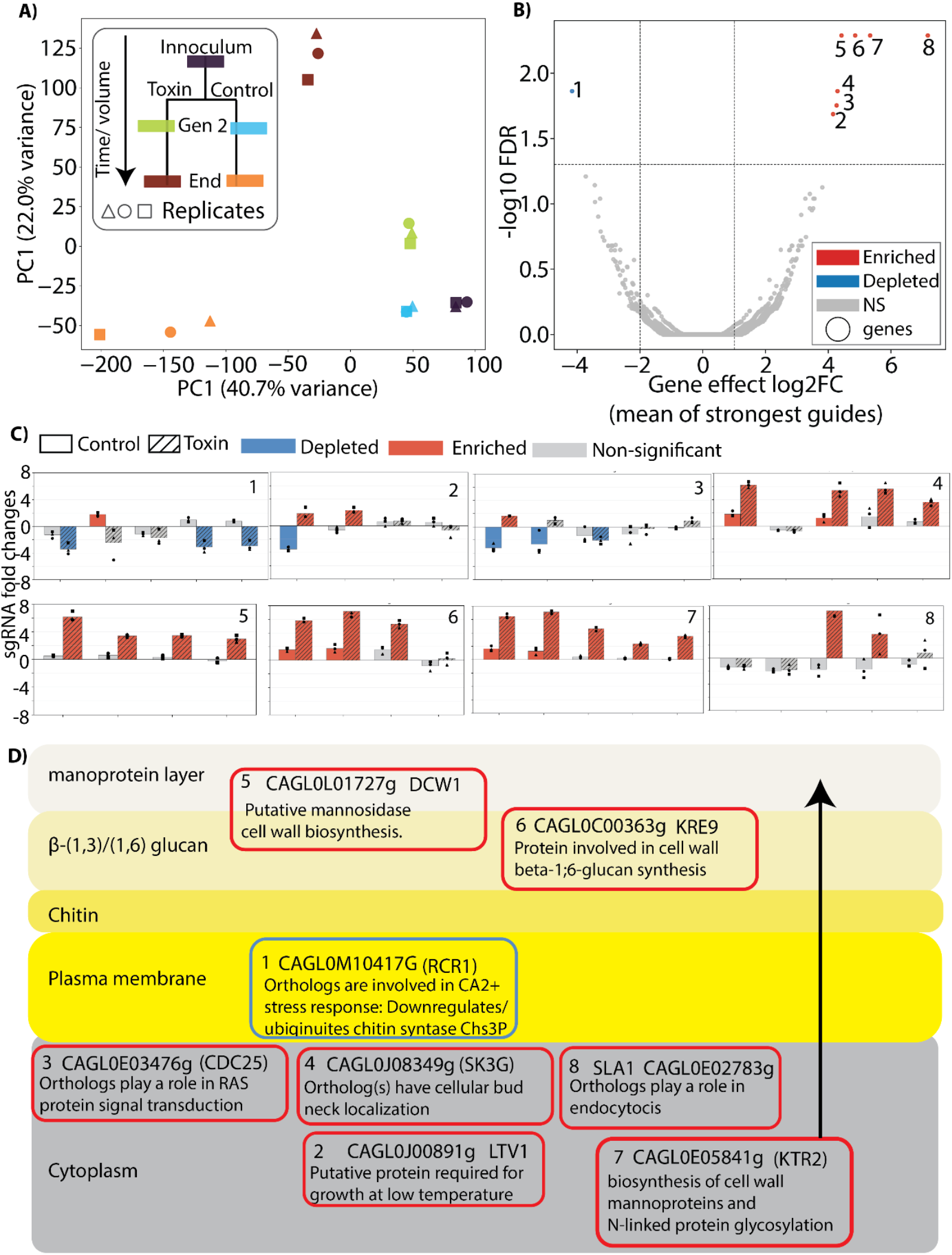
(**A**) Principal component analysis (PCA) of sgRNA library composition. The library was sampled from the inoculum (dark purple), after 2 generations (Gen 2), and after 10 generations (End), grown with toxin (green, dark red) or without toxin (control; light blue, orange). The arrow in the inset indicates increasing time. Symbols (triangle, circle, square) denote the three replicates. (**B**) Volcano plot of gene-level fold changes between inoculum to end samples of toxin exposure relative to the control. The x-axis shows the relative gene effect (log2 fold change, mean of the strongest guides) and the y-axis shows the −log10 false discovery rate (FDR, Benjamini–Hochberg correction). Dashed lines mark the significance thresholds. Genes with significantly enriched (red, resistance) or depleted (blue, sensitivity) sgRNAs are numbered 1 to 8, and non-significant (NS) genes are grey. (**C**) sgRNA fold changes (log2) for the eight numbered genes in control (open bars) and toxin (hatched bars) conditions. Each pair of bars is one sgRNA; bar height is the mean and points show individual replicates. Bars are coloured by significance −log10 false discovery rate (FDR, Benjamini–Hochberg correction with significance thresholds): depleted (blue), enriched (red) and non-significant (grey). (**D**) Predicted location and function of the eight genes in the cell wall and cell, with numbering as in **B** and **C**. Red outlines mark enriched genes and the blue outline marks the depleted gene (RCR1). Gene names are shown for *N. glabratus (CAGL)* and the *S. cerevisiae* orthologs.

A further 22% (PCA2) of the variance was explained by toxin exposure: toxin-treated samples separated from both the inoculum and the control samples along this axis, while all non-toxin libraries clustered closely together (**Fig. 3A**).

To identify genes involved in resistance or sensitivity to the toxin, we combined sgRNA effects into gene-level scores. Because only some sgRNAs per gene are expected to be effective, each gene was scored by the mean log2 fold change of its strongest sgRNAs (top 20%, minimum one) in each direction. Significance was assessed against 500,000 size-matched pseudo-genes drawn from sgRNAs of genes without a strong effect (**Methods**). Genes were called at FDR < 0.05 when their effect also exceeded the thresholds established in the benchmarking screen (**Fig. 2**). This identified eight genes with significantly altered fitness in the presence of the toxin relative to the control: one depleted (sensitivity) and seven enriched (resistance) (**Fig. 3B, C**). Half of these genes (CAGL0C00363g, CAGL0M05841g, CAGL0L01727g and CAGL0M10417g) encode proteins involved in cell wall biosynthesis or its regulation (**Fig. 3D**).

The only depleted gene was CAGL0M10417g. Three of its sgRNAs were depleted in the presence of the toxin, whereas they were neither enriched nor depleted without it (**Fig. 3C**). Its *S. cerevisiae* ortholog, RCR1 (resistance to Congo red)^72^ regulates the chitin content of the cell wall. In response to Ca²⁺ stress, RCR1 promotes the ubiquitination of the chitin synthase Chs3 and its removal from the plasma membrane^73^ (**Fig. 3D**).

Two of the enriched genes, CAGL0J00891g and CAGL0E03476g, showed a different pattern. Their sgRNAs were depleted under control conditions, but this depletion did not occur in the presence of toxin, where the sgRNAs were neutral or slightly enriched. This gives a significant fold change between the two conditions. Orthologs of these genes function in Ras signal transduction (CAGL0J00891g = CDC25) and growth at low temperatures (LTV1 =CAGL0E03476g).

The remaining enriched genes had sgRNAs that were strongly enriched during growth with toxin **(Fig. 3C),** and moderately enriched or not significantly changed without it. Three of these genes are involved in cell wall biosynthesis. The ortholog of CAGL0L01727g (DCW1) is proposed, together with DFG5, to transfer GPI-anchored cell wall proteins from the plasma membrane to the cell wall, where they become attached to β-1,6-glucan^74^. A DCW1 deletion mutant is hypersensitive to zymolyase, and the double deletion with DFG5 is lethal^75^. CAGL0C00363g (KRE9) has orthologs involved in β-1,6-glucan synthesis^76^. CAGL0M05841g (KTR2) has orthologs involved in the glycosylation of cell wall mannoproteins, which are located in the Golgi apparatus and thought to have mannosyltransferase activity^77^. Deletion of KTR2 has been reported to confer partial resistance to the K1 killer toxin^77^. CAGL0J08349g (SKG3) has orthologs that localise to the bud neck^78^.

The gene with the largest difference in fold change between conditions was CAGL0E02783g (SLA1), which is involved in endocytosis. In S. cerevisiae, *SLA1* mutants have an endocytosis defect, reduced tolerance to hyperosmotic and oxidative stress, metals and acidic pH, and reduced thermotolerance^79^.

The sgRNA-level plots of the genes identified in (**Fig. 3C)** showed that, for most of these genes, only some of the sgRNAs had a significant effect, while the remaining sgRNAs targeting the same gene were neutral. This suggests that many genes are targeted by only one or a few effective sgRNAs, which dilutes gene-level summaries and limits the gene-level analysis to strongly responding genes. To capture additional candidates, we therefore analysed individual sgRNAs that were significantly enriched or depleted between the toxin and control screens (**Fig. 4**), applying the fold-change thresholds established in the water control benchmarking screen (**Fig. 2**).

**Fig. 4:**
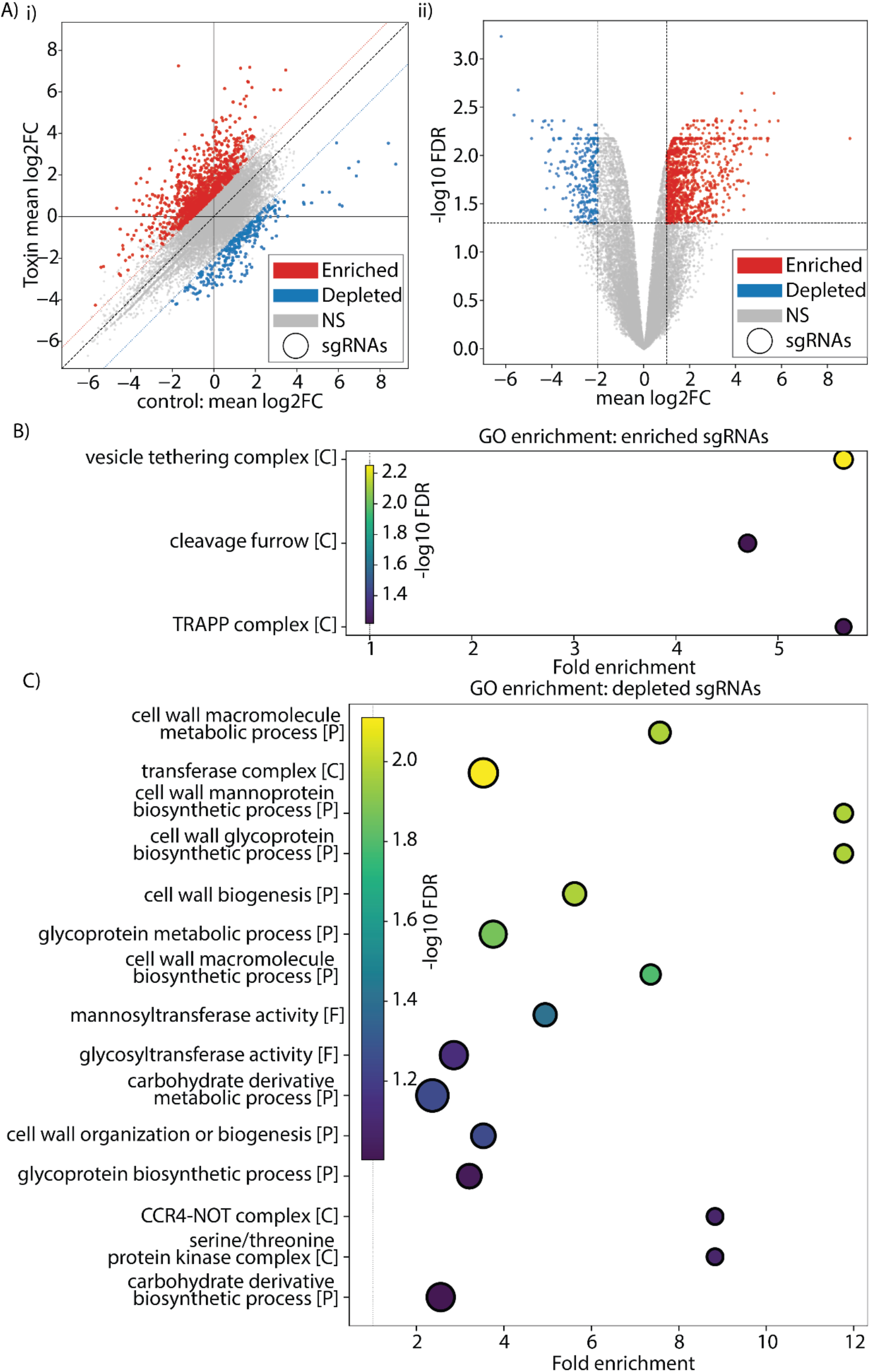
**(A) (i)** Scatter plot of sgRNA fold changes between inoculum and end samples. Fold changes in the toxin screen are shown on the y-axis and fold changes in the control screen on the x-axis. Coloured dashed lines mark the significance thresholds (-2,1), and the fold-change trendline (Spearman’s ρ = 0.63) is shown in black. Each dot represents one sgRNA; significantly enriched (red, resistance) and depleted (blue, sensitivity) sgRNAs are coloured accordingly. **(ii)** Volcano plot of the fold-change difference between toxin and control growth. The x-axis shows the sgRNA log2 fold change and the y-axis shows the −log10 false discovery rate (FDR, Benjamini–Hochberg correction). Dashed lines mark the significance thresholds (-2,1). Each dot represents one sgRNA; significantly enriched (red, resistance) and depleted (blue, sensitivity) sgRNAs are coloured as in **(i). (B, C)** GO terms overrepresented among significantly enriched (**B**) and depleted (**C**) sgRNAs (hypergeometric test, Benjamini–Hochberg-adjusted P < 0.1; background: all 5,168 targeted ORFs with GO annotations). GO terms are listed on the y-axis and fold enrichment is shown on the x-axis. Colour indicates the multiple-testing-corrected FDR, and circle size indicates the number of genes annotated to the GO term.

The majority of sgRNAs in the libraries grown in the control and toxin screen had similar fold changes (**Fig. 4Ai**). Using the noise filters established while benchmarking our data, we found comparable amounts of sgRNAs being enriched (Control 2528, toxin 2522) or depleted (Control 1313, Toxin 1566) (**Fig. S10).** To infer the biological functions affected, we performed a Gene Ontology (GO) enrichment analysis on the depleted sgRNA sets, using the GO terms of the genes they target **(Fig. S11)**. Among the depleted sgRNAs, GO terms associated with the proteasome complex, the ribosome complex and cation-transporting ATPases were overrepresented in both the control and the toxin screens **(Fig. S11)**.

To determine the toxin-specific effect, we looked at fold-change differences between the drug and control screens. We found 289 significantly depleted and 1065 significantly enriched sgRNAs **(Fig. 4Aii)** which passed the noise filter established earlier **(Fig. 2).**

GO analysis of the enriched sgRNAs revealed one overrepresented term at FDR < 0.05: vesicle tethering complex (**Fig.4B)**. At a more permissive threshold (FDR < 0.1), we also observed cleavage furrow and TRAPP complex (**Fig.4B)**. Closer inspection of the genes underlying these terms showed that sgRNAs targeting all core subunits of the TRAPP complex (*BET5*, *BET3*, *TRS23* and *TRS31*) were enriched. TRAPP is involved in intracellular trafficking in yeast, mediating ER-to-Golgi transport as well as Golgi-to-plasma membrane transport^80^. sgRNAs targeting *YPT31*, which is activated by TRAPPII to regulate Golgi-to-plasma membrane transport, were also enriched^80^. In addition, sgRNAs targeting *SEC10* and *SEC6*, which encode components of the exocyst complex, were enriched^78^ (**Fig. S12A).**

GO analysis showed that the depleted sgRNAs mainly target genes involved in cell wall biogenesis (Fig. 4C; FDR < 0.05). Within the mannoprotein layer, we found depletion of sgRNAs targeting five genes involved in N-linked mannan synthesis (*MNN2*, *MNN10*, *MNN11*, *ANP1* and *MNN9* CGD)^78^. Of these, disruption of *MNN9* is known to compromise cell wall integrity^81^. We also observed depletion of sgRNAs targeting *PMT2* and *PMT4*, which encode O-mannosyltransferases required for O-linked mannan synthesis (**Fig. 4C) (Fig. S12B).**

Within the β-glucan layer, sgRNAs targeting *EXG1* (encoding an exo-1,3-β-glucanase) and *KNH1* (involved in β-1,6-glucan synthesis) were depleted. Deletion mutants of both genes were previously shown to be hypersensitive to the killer toxin K1^82^. This is consistent with the depletion we observe. Notably, sgRNAs targeting *KRE9*, a paralog of *KNH1*, were enriched in our screen, in agreement with the reported resistance of *KRE9* deletion mutants to K1^83^. Based on these findings, we checked for enrichment of sgRNAs targeting KRE1, which is also known to lead to resistance to K1 and found one of the sgRNAs significantly enriched between the two conditions **(Fig. 4C**) **(Fig. S12C).**

At a more permissive threshold (FDR < 0.1), we also observed depletion of sgRNAs targeting genes involved in cofactor and energy metabolism (*RIB4*, *COQ1*, *PDX1*) and of three subunits of the CCR4-NOT complex (*POP2*, *CCR4* and *CDC36*)^78^ (**Fig. 4C)**.

Together, these results suggest that the activity of the YT481 toxin depends on cell wall composition and on vesicular trafficking. In the outer mannoprotein layer, knockdown of genes involved in the anchoring and processing of cell wall mannoproteins led to enrichment. These included *DCW1*, which, together with *DFG5,* is proposed to transfer GPI-anchored proteins to the cell wall, and *KTR2*, a putative mannosyltransferase whose deletion is reported to confer partial resistance to K1. In contrast, knockdown of genes required for N-linked mannan synthesis (*MNN2*, *MNN10*, *MNN11*, *ANP1* and *MNN9*) and O-mannosylation (*PMT2* and *PMT4*) led to depletion, suggesting that the extent of mannan extension, rather than mannoprotein presence alone, determines susceptibility. In the β-glucan layer, the phenotypes of *EXG1*/*KNH1 (*sensitive) and *KRE9/KRE1* (resistant) knockdown mirror those reported for the K1 killer toxin, which targets β-1,6-glucan, suggesting a similar interaction with the cell wall. Finally, inside the cell, knockdown of genes involved in the secretory pathway, including the TRAPP complex, *YPT31* and the exocyst components *SEC10* and *SEC6*, tentatively conferred resistance, indicating that toxin susceptibility may depend on a functional secretory pathway.

## DISCUSSION

### A CRISPRI library enables genetic interrogation of *N. glabratus*

We report the first genome-scale *N. glabratus* CRISPRi library to our knowledge. The library has been designed based on principles derived from *S. cerevisiae,* the most closely related organism with an available CRISPRi library and incorporates key characteristics of *N. glabratus* **(Fig. 1)**. The characterisation data, including the first reported ATAC-seq dataset of *N. glabratus* generated in this study, can be used to inform the design of genome-scale genetic investigation libraries (**Supplementary notes 1-4)**. The library enables investigation of *N. glabratus* ATCC2001 and complements the existing deletion collections^45^, HERMES transposon^46^, and *N. glabratus* CRISPRa system^84^.

One key advantage of the library is the ability to resolve its composition through amplicon sequencing of the isolated plasmid pools. This enables affordable and low-effort resolution of library populations. Because of this, the library pool lends itself to parallelisable growth screens. Individual sgRNAs can be easily re-cloned through Golden Gate assembly for individual fitness characterisation. Additionally, the library enables genetic investigation of essential genes through partial knockdown. We observed sgRNAs targeting essential genes to be progressively depleted over time **(Fig. 2D, E)**; therefore, we advise against continuous propagation of the library and recommend limiting the number of passages before use.

The library was designed using a model with limited predictive power (ρ ≈ 0.26) and by maximising the spacing of sgRNAs within the proposed optimal targeting region of each gene (**Fig. 1B, C).** Despite our efforts to include as many effective sgRNAs as possible, we still observed differences between sgRNAs targeting the same gene (**Fig. 3C, Fig. S11)**, indicating that not all sgRNAs achieve the same level of repression. Analyses using this library should therefore examine individual sgRNAs in addition to gene-level summaries.

### Repooling subpools reduces inequality in library composition

While trying to use our library, we found that our library contained unequally distributed variants. We found several solutions in the literature to reduce this problem, such as reducing sgRNA pool inequality prior to transformation^85^ and increasing transformation efficiency^86^ to reduce the bias introduced during transformation. The repooling strategy described here complements these solutions by tackling library inequality after library transformation **(Fig. 1D, Supplementary notes 5,6).** Furthermore, creating subpools to mix and match library composition also enables researchers to deliberately introduce bias (e.g. to counteract genetic drift prior to screening). Finally, this strategy helps to counteract other problems that might arise during library cloning of non-model organisms such as genetic drift or contamination.

### Library screening reveals cell wall composition and vesicle transport are associated with YT481 sensitivity

Due to the lack of inducibility, the library is mainly suited to study externally supplied selective pressures. In this study, we show how the library can be used to study a yeast killer toxin; however, the library lends itself to all types of ON/OFF selective pressures. We observe a clear separation between library samples grown in the presence or absence of the toxin, enabling us to identify key genes and processes involved in toxin resistance (enrichment) and sensitivity (depletion) **(Fig. 3,4)**.

Genes associated with cell wall composition appear to play an important role in both resistance and sensitivity to the toxin. This may reflect differences in the exposure and affinity of the toxin’s cell wall target, since different killer toxins have been reported to bind with different affinities to different polysaccharides and cell wall fractions^87–90^. Binding of mannoproteins and altered toxin resistance upon changes in mannoprotein composition has been reported using binding assays for several killer toxins, including HM-1^87^, PMKT2^88^, K28^89^ and KT412^90^. We observed that knockdown of *EXG1*, *KNH1*, *KRE9,* and KRE1 results in similar phenotypes to those reported for the S. cerevisiae killer toxin K1, which targets β-1,6-glucan, suggesting a similar interaction with the cell wall **(Fig. 3,4)**. Alternatively, the toxin could directly degrade cell wall components, as has been shown for K5 and *Wickerhamomyces* toxins, with altered cell wall composition leading to increased resistance^91^.

We also found that genes involved in vesicular trafficking may play a role in resistance to the toxin **(Fig. 3,4)**. This could reflect reduced delivery of the toxin’s target to the cell wall, or a toxin-specific interaction with the endocytic (SLA1) and exocytic machinery (TRAPP complex), as has been shown for K28^39^.

### Limitations of this study

Although we show enrichment and depletion of genes and sgRNAs in the presence of the toxin-containing supernatant, we do not directly show altered sensitivity of the corresponding knockdown strains. The selective effect of the added supernatant could be due to a single toxin, multiple toxins, or nutrients in the supernatant. Because we did not observe any nutrient-associated phenotypes in our significantly depleted sgRNAs, we consider the selective pressure to be mainly due to antifungal activity. It remains unknown whether the supernatant contains one or several toxins, and resolving this would require fractionation and purification of the active compound(s). In addition, because enrichment and depletion depend on the other variants competing within the pooled screen, fast-growing strains may be enriched when a toxin inhibits only a subset of variants. Such enrichment would reflect a lack of increased sensitivity rather than true resistance. To validate sensitivity and susceptibility, sgRNAs targeting the identified genes (*KRE9*, *DCW1*, *KTR2*, *SLA1* and the TRAPP subunits) need to be recloned and validated using MIC assays.

## CONCLUSION

In summary, we present the first genome-scale CRISPRi library for *N. glabratus*, together with design principles for its construction and characterisation that could be adopted for other non-model yeasts. We show how the library can be used in pooled growth screens, which can be applied to a variety of questions, including the screening of antifungal compounds and killer toxins, and are suited to any selective pressure that can be applied in an ON/OFF manner. Combined with a turbidostat setup, the approach lends itself to parallelisable growth screens. Together with amplicon-sequencing readout of the plasmid pools, this provides an affordable, low-effort route to identifying gene targets and indications of the modes of action of selective pressures in *N. glabratus.* We exemplify this by investigating the mode of action of a killer toxin secreted by an in-house *W. anomalus* isolate and find its killing activity is influenced by repression of genes affecting cell wall composition and vesicle trafficking.

## MATERIALS AND METHODS

### Culturing conditions

*N. glabratus* was grown in SC medium (**Table S1**).

E. coli cultures were incubated at 37 °C with shaking at 200 rpm in LB medium supplemented with kanamycin (0.05 mg/mL). Solid media were prepared with 2% agar and incubated at 37 °C. Chemically competent E. coli were prepared and transformed using standard CaCl2/heat-shock procedures.

*N. glabratus* ATCC 2001 HTL^45^ was grown on Synthetic complete (SC) medium using glucose as a carbon source. Plasmid-containing transformants were grown on SC medium with omitted amino acids indicated by – and the medium was buffered with 1x pH 4.0 McIlvaine buffer (pH 4.0)^92^. Overnight cultures were incubated at 30 °C with shaking at 200 rpm. Transformants were grown on SC plates containing 1.6% agar at 30 °C.

### DNA isolation

*N. glabratus* ATCC2001 htl cultures were grown overnight and freeze-dried. 50 mg of freeze-dried culture was resuspended in 100 μL TE buffer. DNA was extracted using the Macherey-Nagel NucleoSpin Microbial DNA isolation kit with two adaptations to the manual. First, cells were sheared using Bead milling (20 s, 30 Hz) with type C beads. Second, the ethanol washing step was repeated 4 times to obtain the high DNA purity required for Nanopore and Illumina sequencing. To analyse the genomic DNA fragment length, the isolated DNA was separated using a 0.8% agarose gel and visualised using ethidium bromide. Concentration and purity values were measured using the NanoDrop spectrophotometer and Qubit fluorescent DNA quantifier. The isolated DNA was used as a template for both Nanopore and Illumina sequencing.

### Nanopore sequencing

For nanopore sequencing, the DNA was first repaired using the NEBNext® FFPE DNA Repair Mix. Nanopore adapters were ligated to the repaired DNA using the NEBNext quickT4 adapter mix and ligation buffer. The adaptor-ligated DNA was mixed with sequencing buffers and loaded onto the MinION R10.4 flow cell. Basecalling of the sequencing file was done using Guppy. Between each step, DNA was isolated using Ampure beads, and DNA concentration was measured using Qubit.

### Illumina sequencing

For Illumina sequencing, genomic DNA was fragmented using NEBNext® dsDNA and processed using the NEBNext® Ultra™ II DNA Library Prep with Sample Purification Beads kit. Samples were barcoded using NEBNext® Multiplex Oligos for Illumina (Dual Index Set 1) and sequenced on the NextSeq 1000 system.

### Atac sequencing

*N. glabratus* ATCC 2001 HTL cells were grown in ChiBio turbidostats and spun down at 3000 RPM for 10 minutes to harvest a cell pellet of 5 * 10^6 cells. The pellet was washed twice in sorbitol buffer (1,4 M Sorbitol, 40 mM HEPES-KOH, 0.5 mM MgCl2, pH 7.5). Cells were resuspended in 100 ul sorbitol buffer and incubated with 900 U lyticase for 30 min at 30 °C, 300 RPM. The resulting spheroplasts were spun down at 500 g for 10 min. The pellet was resuspended in ice-cold sorbitol buffer, and subsequent steps were conducted on ice in a 4 °C room. The pellet was washed twice and resuspended in 50 ul tagmentation buffer (25 ul 2x TD buffer, 16.5 Ul PBS, 5 ul nuclease free h20, 0.5 ul 1% v/v Digitonin, 0,5 ul 10% Tween-20, and 2.5 ul TDE1 tagmentation enzyme). The tagmentation reaction was performed at 37 c 300 RPM, for 30 minutes. DNA was isolated using the GENEJET PCR Clean-Up kit with added isopropanol. The isolated tagmented DNA was used in a PCR reaction using barcoded primers. Tagmented DNA was amplified in 12-15 cycles, determining the optimal cycle number according to the method described by Buenrostro^93^. Amplified DNA was purified using NucleoMag beads (REF 744970.50), Macherey-Nagel XT beads and sequenced on the NextSeq 1000 system.

### Sequencing and assembly

Nanopore reads with a sequence quality below 10 were filtered, and the remaining reads were used for assembly and polishing. Initial assembly of the genome was done using Flye^94^. The assembled genome was polished using Medaka (https://github.com/nanoporetech/medaka) with default settings for two rounds. The Medaka assembly was aligned to the CBS138 reference chromosomes ( obtained from the Candida Genome Database, on 28 September 2022^95–97^ ) with NUCmer from MUMmer4^98^. Alignments were filtered to one-to-one matches (delta-filter -1), and alignment coordinates and SNPs were extracted (show-coords, show-snps). Contigs without a match in the reference were identified by inspection of the coordinates, removed from a copy of the assembly and stored separately.

Illumina single-end reads were mapped to the retained contigs with Bowtie2^99^ using default settings in unpaired mode and without trimming. Alignments were converted to BAM, sorted and indexed with SAMtools^100^ and checked with Picard ValidateSamFile^101^. Duplicates were removed with Picard MarkDuplicates (REMOVE_SEQUENCING_DUPLICATES TRUE). Pilon 1.24^102^ was run once to produce a VCF of candidate variant sites. A read group was added with Picard AddOrReplaceReadGroups, and indels were realigned with GATK 3.8^103^ using the Pilon VCF as known sites. The assembly was then polished with Pilon on the realigned alignments (--mindepth 0.5, --changes, --tracks).

The polished assembly was aligned to CBS138 again and split into one file per contig. Contigs that overlapped each other (contigs 44 and 50) were trimmed at the overlap. Contigs that belong to the same chromosome were joined in the order and orientation shown by the alignment, with a spacer of 1,000 N, using custom Python scripts. A contig of about 7.2 kb (contig 32) that lay within a region of another contig (contig 21) was inserted into that contig by splitting it at the flanking alignment positions. Each change was checked by re-aligning to CBS138 and by dot plots, and the SNPs of the joined and unjoined assemblies were compared. Sequences were named after the CBS138 chromosome they align to. The final assembly (C_glabrata_ATCC_2001_HTL_BL_contigs_merged.fasta) was indexed with samtools faidx and is used in all following steps.

Identifying most frequent transcription start sites using cage-seq Cage-seq data was obtained from Aoyata et al^63^ and used to infer the most frequent transcription start sites using a custom Python script (supplementary data). Reads that contain the sequence TCGTATGC were kept and trimmed to their first 25 nt. Reads were converted to FASTQ with constant dummy quality values **(Bioconvert**^104^) and mapped to CBS138 with Bowtie2 (default settings, unpaired). Unmapped reads and reads with mapping quality 0 were removed. Duplicate reads were kept because the read count at a position is the signal. Each read was assigned to the closest downstream ORF on the same strand (bedtools closest -s -D a -iu) using the CBS138 annotation. Only reads 1 to 2,000 bp upstream of the start codon were kept. For each ORF, reads were counted per start position, and the position with the highest count was taken as the fTSS. Tied TSS regions were resolved by picking the TSS closest to ATG. The identified fTSS for each ORF was stored in a table.

### Extracting sgRNA target regions

The CBS138 ORF positions were transferred to the in-house assembly by mapping the first 100 bp of each coding sequence with Bowtie2 (default settings). The fTSS position of each ORF was inferred by subtracting the previously identified fTSS from the ATG position. This assumes that the distance between fTSS and the start codon is the same in both assemblies. Genes without a CAGE-derived TSS received a default distance of 50 bp. A custom Python script was used to extract regions for sgRNA design. For each ORF, two sgRNA regions relative to the position of the fTSS (200-0 bp upstream and 0-300 bp downstream) were extracted from the assembly. The whole window from 200 bp upstream to 300 bp downstream was stored as a strand-aware BED file with one 500 bp interval per ORF and used during ATAC-seq analysis.

### Creating and filtering potential sgRNAs

SpCas9 (NGG) target sites in each region were identified with FlashFry 1.15 ^105^. A FlashFry database was built from the in-house assembly, and candidate guides were found with the discover command at default settings. A custom Python script kept a guide if FlashFry reported only one target in the genome (OTcount 1). Each guide is stored as the 23-nt target (20-nt protospacer and PAM) with its start and end position within the region. The 200–0 bp and 0–300 bp sets were designed and filtered separately.

### Nucleosome occupancy (ATAC-seq)

Single-end ATAC-seq reads were checked with FastQC^106^ and trimmed with Trimmomatic^107^ in single-end mode: a sliding window (30 bases, mean quality 28), then Nextera adapter clipping. The reads were mapped to the in-house assembly with Bowtie2 (default settings, unpaired). SAMtools removed unmapped reads and reads with mapping quality 0, and Picard MarkDuplicates removed duplicates. The number of primary mapped reads was used as library size. Per-base read depth over the 500 bp window of each gene was calculated with bedtools coverage -d, divided by the library size and multiplied by 1,000,000. The depth lists of minus-strand genes were reversed, so that all windows follow the direction of transcription. The accessibility score of a guide is the mean normalised depth over its target. No correction for the Tn5 insertion offset was applied.

### Characterising potential guides

To obtain 30-mer sequences, the 23-nt targets were mapped back to the in-house assembly (Bowtie2, default settings). The intervals were extended by 4 bp on the 5′ side and 3 bp on the 3′ side of the guide (bedtools slop -s), and the 30-nt sequences were extracted with bedtools getfasta. The secondary structure of each sgRNA construct was predicted with RNAfold from the ViennaRNA package^108^. At default settings (minimum free energy, 30 °C). The construct consisted of an HDV ribozyme sequence (72 nt), the target sequence including the PAM, and the sgRNA scaffold (80 nt), 175 nt in total. The minimum free energy was used as the folding score.

A sequence-based score was calculated with SSC^66^ For the 20-nt protospacer of every guide (PAM removed), using the human CRISPRi matrix.

For each guide set, one table was built with a custom Python script. It merges the filtered guide table, the position of the guide relative to the TSS, a flag for guides that contain TTTT (a Pol III terminator), the 30-nt sequence context, the ATAC-seq accessibility score, the RNAfold energy and the SSC score, joined on the guide sequence. Guides whose 23-nt sequence occurred more than once in the table were removed.

### Predicting sgRNA efficacy

Growth data of sgRNAs targeting essential genes in *S. cerevisiae*^59^ were used as a proxy for sgRNA effectiveness. The dataset already contained the chromatin state of each target, the sgRNA folding energy and the fold change of each sgRNA. The dataset was extended with features identified for the *N. glabratus* guides. The 30-nt sequence contexts were extracted in the same way as described previously, except that the guides were mapped to the *S. cerevisiae* ORF genomic sequences with 1,000 bp of flanking sequence (SGD project. https://www.yeastgenome.org/S288C_reference/orf_dna/ORF_genomic_1000, on 30 May 2024^109^ instead of a reference genome. The SSC score and the TTTT flag were calculated as for the *N. glabratus* guides. The on-target activity of the *S. cerevisiae* guides was also predicted with Rule Set 2^67^ from their 30-nt sequences, using the Azimuth Python package (Azimuth 2.0 <u>Releases · MicrosoftResearch/Azimuth</u>) with no protein information added. Predictive capacities of SSC and Rule Set2 were evaluated by plotting their predictions against the log2 fold changes of sgRNAs and computing their Pearson and Spearman correlations.

Following the approach of Yu et al. (2024)^54^ a mixed-effects random forest (MERF;^68,110^ MERF package) model was implemented using scikit-learn^111^. The model uses guide information as observations and the maximum fold change of genes targeted as clusters. The input features are the 30-nt sequence context, one-hot encoded as 30 positions with four nucleotides each (encoding functions from Yu et al., 2024)^54^ , the SSC score, the ATAC-seq accessibility score, the folding energy and the TTTT flag. A model was trained with and without knowledge of the distance to the transcription start site on the *S. cerevisiae* dataset and evaluated on held-out guides (20% test split, fixed random seed). The predictive power of both models was evaluated by comparing predictions with and without the linear mixed-effects model on the test dataset. Model parameters were analysed using the SHAP Python package.

Guides were scored using the fixed-effect random forest model described above. Up to five guides for each gene were selected using a custom Python script according to the following workflow. First, the 200-0bp guide dataset was selected. Guides with no predicted effect were filtered, and the remaining guides were picked according to the following rules.

1. From the candidate guides, pick the guide positioned furthest upstream in the targeting region
2. From the remaining guides, pick the guide positioned furthest downstream of the targeting region
3. From the remaining guides, pick the two guides with the highest predicted effectiveness
4. Finally, pick the predicted least effective guide to avoid selection based on a possibly overfitted model.

If fewer than 5 guides are generated for an ORF, the script attempts to select the remaining guides from the 0-300bp targeting file, repeating the steps used for the 200-0bp guide dataset. Selected guides were stored in a CSV file. To generate oligopools, the 20-nt spacer of each guide was flanked by cloning overhangs that contain BsmBI (Esp3I) sites (5′-CATCGTCTCAGACTTT and 3′-GTTTTGAGACGGCAG), giving 51-nt oligos. The full oligopool is listed in **Table S2**.

### Creation of a chassis strain

Plasmids and primers are listed in the supplementary (**Table S3 and S4).**

To facilitate potential cybergenetic engineering, we created a plasmid encoding the fluorescent protein-expressing gene *mVENUS* and the Nourseothricin resistance marker <u>nourseothricin N-acetyl</u> <u>transferase</u> (*NAT*). The mVENUS-NAT region of the plasmid was extended with two 500 BP ADE2 homology arms via overlap PCR, and the construct was integrated into the ADE2 locus via high-efficiency transformation^112^. Transformants were grown on nourseothricin, and the presence of the construct was verified using colony PCR. The dCAS9-MXi-expressing plasmid CgTK22 52,53 transformants were recovered on SC-leu- media and verified using colony PCR. The resulting strain was used as a chassis for cloning of the CRISPRi library.

### Cloning of the CRISPRi library

The sgRNA acceptor domain was amplified from YTK050 using primers pTV001 and pTV002 the resulting amplicon was digested using BsaI and cloned into the scCEN/ARS carrying acceptor vector pRS414, which was digested with BsmBI through ligation. The resulting acceptor vector was used for sgRNA cloning. Guide RNAs were ordered as Oligo pools from IDT at a concentration of 1 pmol per oligo. Oligo pools were double-stranded and cloned into the sgRNA acceptor described by Billerbeck et al. ^57^ via Golden Gate cloning using the protocol described by De Vroet et al^113^. After Golden Gate cloning, plasmids were transformed into chemically competent E.coli DH5α. Transformants were grown in Luria broth (LB) with kanamycin, and plasmids were harvested using the GeneJET Plasmid Midiprep Kit ( K0481) To estimate the number of unique plasmids obtained for each Golden Gate reaction, 10% of transformants were plated on LB 2% agar plates and the number of white colonies was counted and multiplied by 9 to infer the *E. coli* colony number. To avoid pollution of the sgRNA library with acceptor vectors carrying the GFP dropout, cultures containing green transformants were discarded. The sgRNA plasmid pools were subsequently transformed four times into the *N. glabratus* chassis strain previously described using high-efficiency LIOAC transformation^114^. Transformants were recovered on SC-leu-trp- media, and colony counts were recorded. Colonies were scraped and resuspended in 3000 ul SC-leu-trp- media containing 20% glycerol.

Subpools were created by mixing resuspended plate cultures in proportion to their colony counts. For each plate *i* of subpool *p*, the volume added iwasi 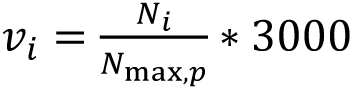 Where N_i_ is the number of colonies and N_max,p_ is the highest colony count for any plate in subpool p. For each subpool, colony density p was calculated by dividing the total number of colonies in the pool, N_p_, by the pooled volume V_p_ according to 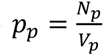. The volume of each subpool M_p_ added to the first library pool was *M_p_* = 25 *ml* ∗ (*P_p_* ∗ *T_p_*)/ ∑*_q_ p_q_T_q_* where T is the number of theoretical plasmids in subpool P and ∑*_q_ p_q_T_q_* represents the sum of all theoretical plasmids multiplied by their colony density. The remaining yeast subpool volumes were stored as glycerol stocks alongside the pooled library. Subpools were regrown from glycerol stocks and sequenced through amplicon sequencing. For informed repooling, pools were regrown and pooled according to repooling weights (**Supplementary note 6**) and yeast subpool OD. The resulting library was spun down, resuspended in SC leu-trp medium containing 20% glycerol and frozen as a glycerol stock.

### Toxin production

Overnight cultures of strains yAMV481 were grown in 5 mL SC complete medium at 25 C 200 RPM. Overnight cultures were used to inoculate 500 mL of 2xSC complete medium in 5L shake flasks. Strains were grown until they reached an optical density of 10. Toxin production was tested via halo assay according to the protocol described by Prins et all ^115^ using a1 ml aliquot of the culture for spotting and *N. glabratus* carrying the CRISPRi plasmid as background. The remaining supernatant was cooled and centrifuged at 3000 G for 30 minutes. Supernatant was sterile-filtered using a 0.2 μm filter and concentrated using an Amicon 3 kDa filter concentrator. During centrifugation and concentration the supernatant was kept stored chilled. Prior to competitive growth screens, toxin potency was tested using MIC assays.

### MIC assays

MIC assays were conducted according to the microtiter immunity protocol described by Prins et al^115^. In brief, sensitive cells expressing the CRISPRi library and a non-effective sgRNA were seeded to an OD_600_ of 0.03 in minimal medium with serial dilutions of the antifungal. OD_600_ was recorded in (TECAN/Synergy Mix). We defined the minimal inhibitory concentration (MIC) as the dilution in which cells exposed to the toxin grew to 50% of the OD of control cells within 24 hours.

### Competitive growth screens

Libraries were grown from 330 ul glycerol stock for 12 hours in 50 mL 2X SC Leu-TRP- medium. 25 ml of the library was spun down and used to inoculate 20 ml ChiBio turbidostats containing 1X SC Leu-TRP- with and without 1x MIC50 of the toxin screened. Turbidostats were fed 200 mL of medium, and the first 40 mL of waste outflow was collected as a sample; cultures were left to grow in turbidostat mode at OD600 2. After depleting all medium, the cultures were left to grow until stationary phase, and the remaining culture was used as a sample. Screens were conducted in triplicate on the same day. Two additional water control screens were conducted separately using the same inoculation and sampling procedure. Screens were conducted at 25 °C.

### Amplicon sequencing

Cultures were harvested by centrifugation at 3000 × g for 10 min, and the supernatant was discarded. Cell pellets were resuspended in lyticase buffer (1 M sorbitol, 200 mM Na₂-EDTA, 14 mM β-mercaptoethanol, supplemented with 4,000 U/mL lyticase, Sigma-Aldrich # L2524) and digested overnight at 30 °C. Following digestion, cultures were centrifuged again (3000 × g, 10 min); the supernatant was discarded, and plasmids were extracted from the pellet using a GenElute plasmid miniprep kit, eluting in 20 µL Milli-Q water. Plasmids were amplified in a two-step PCR, first adding universal overhangs (P_REV2, P_FW2). And subsequently adding Ilumina adapters (P701-704,707-712 and P509-514). Amplicons were purified using NucleoMag beads and sequenced through Macrogen and on the NextSeq 1000 system (sequencing depth 3-10 million reads).

### Amplicon data processing

Reads were processed similarly to Mukerhee et al ^52^. In brief, a synthetic chromosome was created from all guides designed in the library using a custom Python script (variants_to_synchrom_full_genome.py). Each guide (the first 20 nt of the 23-nt target, without the PAM) was placed between the sgRNA scaffold sequences adjacent to the spacer and stored as a construct. Each construct was named after the gene, the TSS distance and the position of the guide within its design region (a suffix marks a second guide of the same gene at the same position in the other region). All constructs of the library were concatenated into one sequence (Synchromosome1), separated by N linkers. The script also wrote SAF annotation files with one feature per construct. The synthetic genome was indexed using bowtie2-build and used for amplicon alignment.

Fastq reads were trimmed using Trimmomatic (^107^ phred +33); the first 35 bases were removed (HEADCROP:35), reads were cropped to 40 bases (CROP:40), low-quality ends were trimmed with a sliding window of 34 bases and a mean quality of 28 (SLIDINGWINDOW:34:28). The resulting reads contain the spacer sequence and 10 bases of the adjacent scaffold regions. These reads were mapped to the synthetic chromosome using Bowtie2 in the default end-to-end mode, unpaired. Alignments were converted to BAM, sorted and indexed with SAMtools. Alignments were filtered for unique and perfect mapping using (samtools view -q 42 -e ‘[NM]==0’). Filtered alignments were assigned to sgRNAs using featureCounts with the SAF annotation file of the synthetic chromosome using default settings. Counts were stored in a count table, which was used for subsequent data processing.

Read quality was determined using FastQC. To analyse amplicon populations, reads were trimmed using Trimmomatic and mapped to a synthetic chromosome encoding all sgRNA sequences and their surrounding regions. Aligned reads were counted using featureCounts^116^ and the resulting count table was used to infer plasmid ratios in the isolated yeast cultures.

### Filtering and normalisation

Count tables were processed using a custom Python script. Inoculum, first two generations and end-samples were compared. sgRNAs were kept if their mean raw count across the start samples was at least 10. Counts were normalised with the median-of-ratios method: for each sample, the size factor was the median ratio of its counts to a geometric-mean reference computed over the sgRNAs with non-zero counts in all samples. Normalised counts were transformed as log2(x + 1).

### Log2 fold changes and correction of abundance-dependent bias

For each library, the log2 fold change (LFC) of each sgRNA was calculated as log2(end) − log2(start) from normalised counts. A replicate in which an sgRNA had no reads was treated as missing, and an sgRNA was analysed only if at least two replicates were valid. Fold changes were centred on the median of all sgRNAs. LFCs depended on the starting abundance of the sgRNA (sparsely sampled end samples shift low-abundance sgRNAs towards negative values; Spearman ρ between LFC and inoculum abundance was 0.47 before and 0 after correction). In each library, we therefore subtracted the mean LFC trend along inoculum abundance: sgRNAs were ranked by the mean log2 inoculum abundance, divided into up to 40 bins of equal size, the bin means were smoothed with a three-bin moving average and interpolated to every sgRNA. The LFC of an sgRNA was the mean over its valid replicates. Log2 fold change differences were computed by substracting control fold changes from toxin fold changes.

### Guide-level statistics

For each sgRNA, the hypothesis that the mean LFC differs from zero was tested with a moderated t-test across replicates. The variance of an sgRNA was shrunk towards the typical variance of sgRNAs with similar inoculum abundance (deciles of the mean normalised inoculum count; prior degrees of freedom 4; the median variance was corrected by the median of the chi-square distribution), in the manner of empirical-Bayes moderation, and each sgRNA was tested with its own degrees of freedom. P values were adjusted over all tested sgRNAs with the Benjamini-Hochberg procedure. An sgRNA was called depleted if FDR < 0.05, its mean LFC was below −2.0, and all valid replicates had a negative LFC, and enriched if FDR < 0.05, its mean LFC was above 1 and all valid replicates had a positive LFC.

### Gene-level statistics

SgRNAs were combined per gene so that a gene with inactive sgRNAs was not hidden. For every gene, the statistic was the mean LFC of its k strongest sgRNAs in each direction, with k = min(n, max(2, 0.2 n)) for n sgRNAs. Significance was assessed against pseudo-genes: for each combination of n and k, 500,000 random sets of n sgRNAs were drawn with replacement from a null pool and summarised in the same way. Because no control sgRNAs were available, the null pool consisted of all sgRNAs except those of genes with a robust |z| > 4, where z = (mean LFC of the gene − median LFC of all sgRNAs) · √n / σ and σ = 1.4826 × the median absolute deviation of all sgRNA LFCs; this keeps genuine hits out of the null. One-sided empirical P values were calculated for each direction as (1 + number of more extreme pseudo-genes) / 500,001; the two-sided P value was twice the smaller of the two, and P values were adjusted with the Benjamini-Hochberg procedure. A gene was called depleted or enriched at FDR < 0.05 if its effect (the mean LFC of the strongest sgRNAs) also exceeded the same LFC threshold as at the guide level. Genes with a single sgRNA were included min_guides = 1, for which the test reduces to an sgRNA-level comparison with the null pool. The random seed was fixed.

### Toxin versus control comparison

The toxin effect was calculated for each library as the difference between the LFC of the drug arm and that of the control arm, which equals log2(drug end) − log2(control end) because the inoculum is shared. These differences were analysed with the same guide-level and gene-level procedures.

### Gene annotation

The target gene of each sgRNA was read from its identifier (text before the first underscore) and matched to the systematic gene names of the *C. glabrata* CBS138 annotation (Candida Genome Database, genome version s05-m05-r01; annotation files generated 11 October 2026). Gene symbols, descriptions and synonyms were taken from the CGD gene product information (GPI) file.

### Reference gene sets and choice of the fold-change threshold

Genes were classified with a predicted essentiality score based on TMM data ^117^. Genes with a score >

0.8 formed the positive reference set (predicted essential), and genes with a score < 0.2 formed the negative reference set. The remaining genes were classified as other.

### Quality control and diagnostics

Replicate reproducibility was assessed by Pearson and Spearman correlations of log2 normalised counts and of sgRNA LFCs, and by principal component analysis of log2 normalised counts (centred per sgRNA). PCAs and correlations for screens are available upon request.

### Functional enrichment analysis

Gene Ontology (GO) annotations were taken from the CGD annotation file (s05-m03-r44; taxon 284593) and the GO basic ontology (2026-07-26). Annotations with a NOT qualifier or evidence code ND were excluded; annotations were mapped to systematic gene names through CGD identifiers, symbols and synonyms, and propagated to all ancestors along is_a and part_of relations; root terms and obsolete terms were excluded.

*Over-representation analysis.* The gene set consisted of genes called depleted or enriched at the gene level or with at least one depleted or enriched sgRNA; the background was all screened genes with at least one GO annotation. Over-representation of GO terms with 3 to 500 background genes and at least two hits was tested with a one-sided hypergeometric test, and P values were adjusted with the Benjamini-Hochberg procedure within each GO aspect.

### Principal component analysis of library composition

To compare library composition across samples, raw sgRNA count tables were filtered, normalised and subjected to principal component analysis (PCA) in Python. Only the samples of interest (inoculum, generation 2 and end samples, toxin and control, all replicates) were included. sgRNAs were retained if their mean raw count across all included samples was at least 10, which removed sgRNAs with too few reads for reliable quantification. Counts were then normalised for sequencing depth by total-count scaling, in which each library was divided by its total count relative to the mean library size. Normalised counts were transformed as log2(x + 1). Each sgRNA was then standardised across samples (zero mean, unit variance) using scikit-learn’s StandardScaler. PCA was performed with scikit-learn on the sample-by-sgRNA matrix, with samples as observations and sgRNAs as features. The first two principal components were retained and plotted, and the percentage of variance explained by each component is reported on the axes. Samples were coloured by group (time point and condition), and replicates were distinguished by marker shape.

## Data availability

Python scripts and data will be made available upon request.

