## Supplementary Material for "A genome-scale CRISPRi library for *Nakaseomyces glabratus* enables parallel competitive growth screens"

*Correspondence: s.billerbeck@imperial.ac.uk

### SUPPLEMENTARY FIGURES

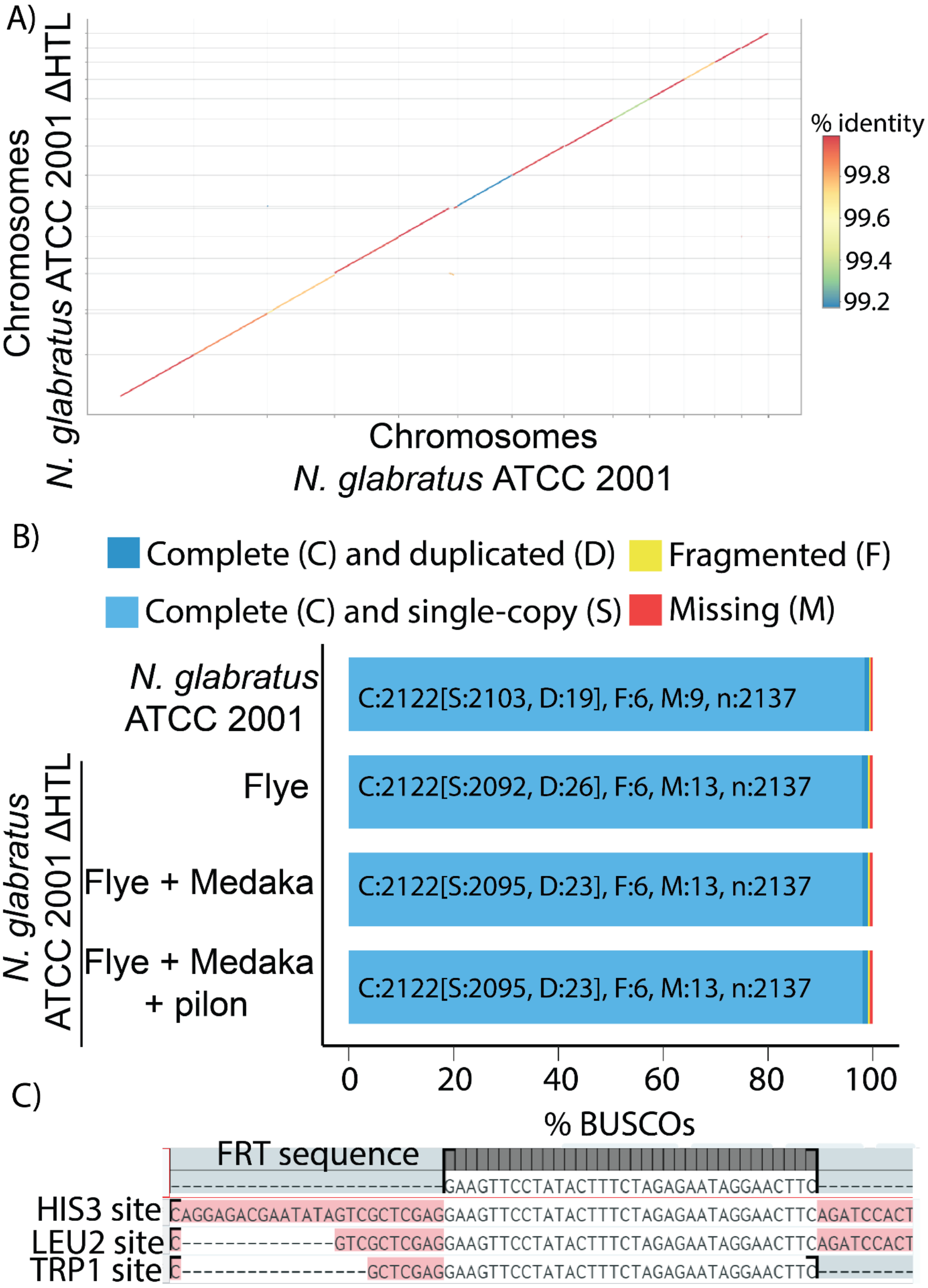

**Supplementary Figure 1. Strain characterisation of N. glabratus ATCC 2001. A.** Genome alignment of the assembled N. glabratus ATCC 2001ΔHTL genome (y-axis) with the previously published N. glabratus ATCC 2001 genome. Overlapping regions are shown as lines whose colour indicates the percentage similarity for all chromosomes (grey boxes). B**. i.** BUSCO analysis of the iterative N. glabratus ATCC 2001ΔHTL genome assemblies (additional tools used to improve assembly are listed as +). The percentage of Single (light blue), Duplicate (dark blue), Fragmented (yellow), and missing (red) saccharomycetes_odb10 BUSCOs is shown on the x-axis. The final assembly was created using FLYE + MEDAKA + Pilon **C.** Alignment of the former HIS3, LEU2, and TRP1-containing regions in the assembly to the FRT site.

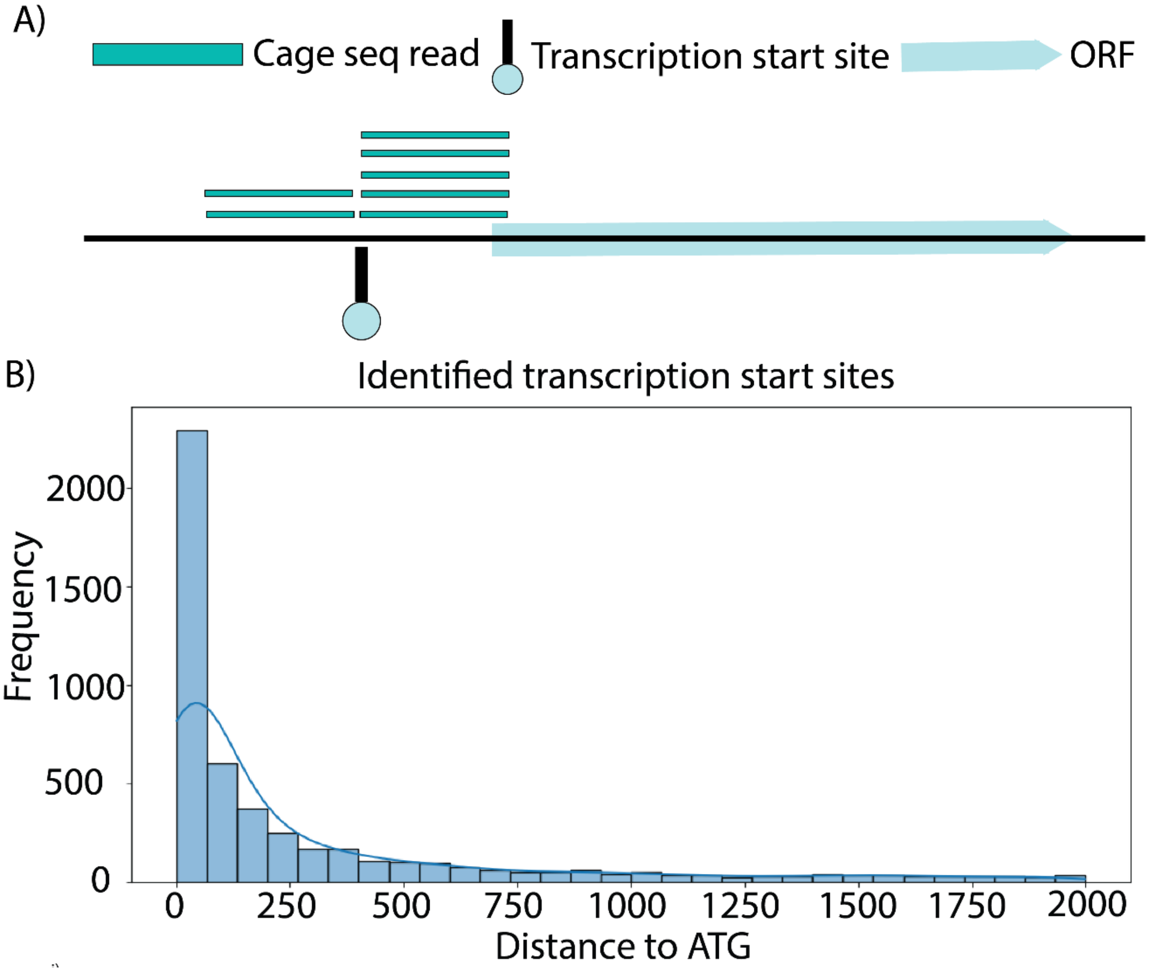

**Figure S2: A.** The highest read density of cage-seq reads for each ORF marks the most frequent transcription start site (TSS). **B.** Histogram showing the frequency (y-axis) of the most frequent transcription start site positions relative to the ORF start (ATG) (x-axis) for ORFs in *N. glabratus*.

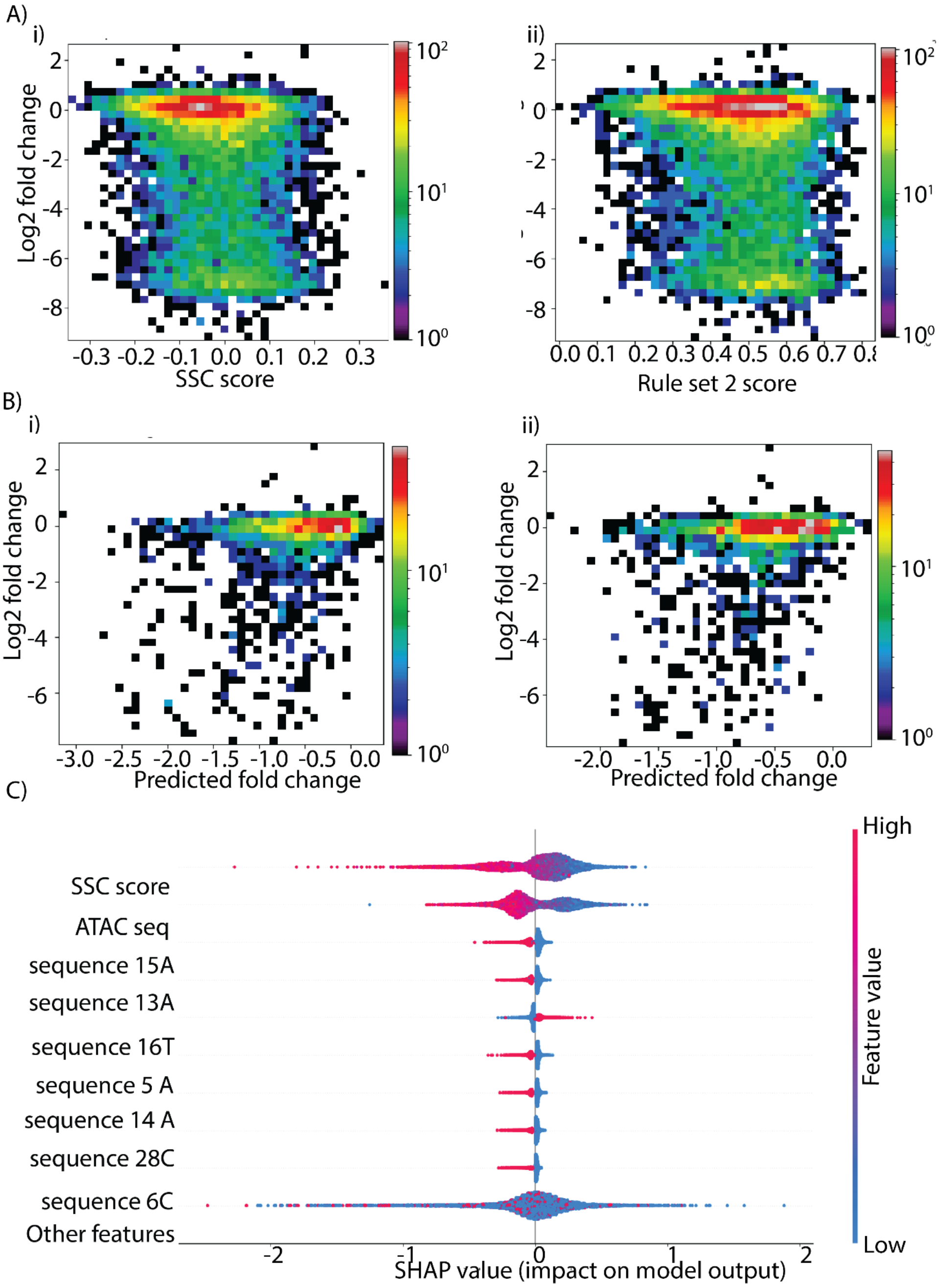

**Supplementary Figure. 3 A.** Predicted fold changes of commonly used predictors (x-axis) against fold changes of guides targeting S. cerevisiae essential genes (y-axis). Guide counts are indicated using heatmaps ranging from $10^0$ (purple) to $10^2$ (red). **i**. Predictions made using SCC (Spearman’s $\rho = 0.21$). **ii**. Predictions made using Rule Set 2 (Spearman’s $\rho = 0.12$).**B.** Heatmaps of predictions made by the trained MERF model (x-axis) against fold changes (y-axis) of left-out cross-validation data. Predictions were made with **(i)** Spearman’s $\rho = 0.38$ and without **(ii)** Spearman’s $\rho = 0.26$ knowledge of the max fold changes of the genes targeted. **C.** Beeswarm plot depicting impact (x-axis) of sgRNA features (y-axis) on predictions made by the MERF model. sgRNA features are shown as individual dots positioned on the x-axis, with feature value shown by colour.

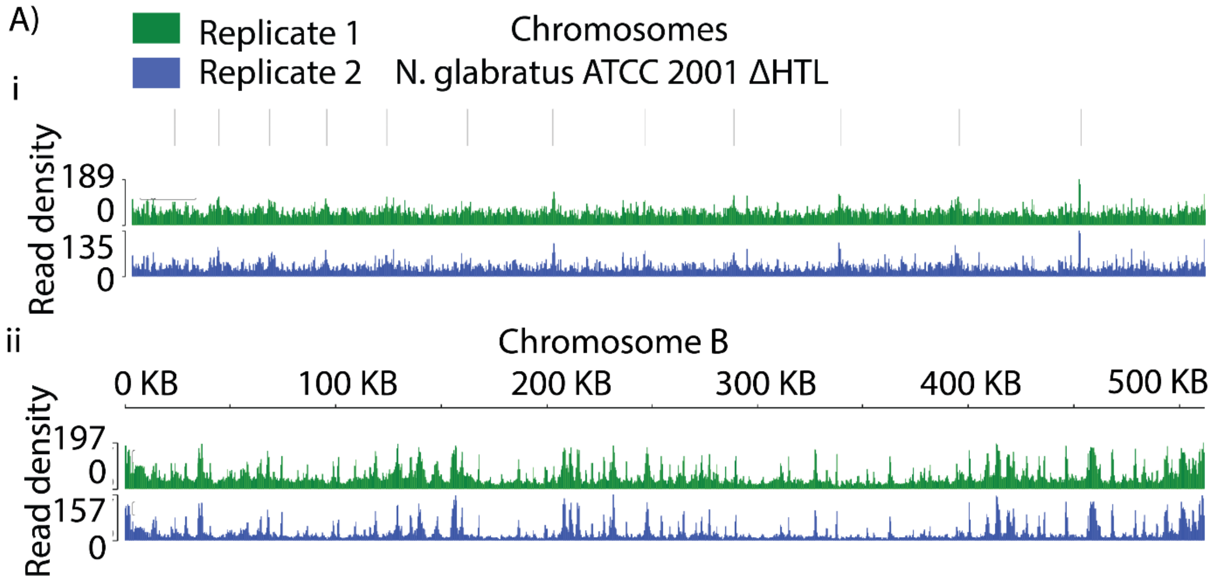

**Figure S4.** Read density of ATAC sequencing reads (y-axis) per sequence position (x-axis) i**.** of the different chromosomes of N. glabratus ATCC 2001 ΔHTL and **ii.** Chromosome B. Biological replicates are shown in green and blue.

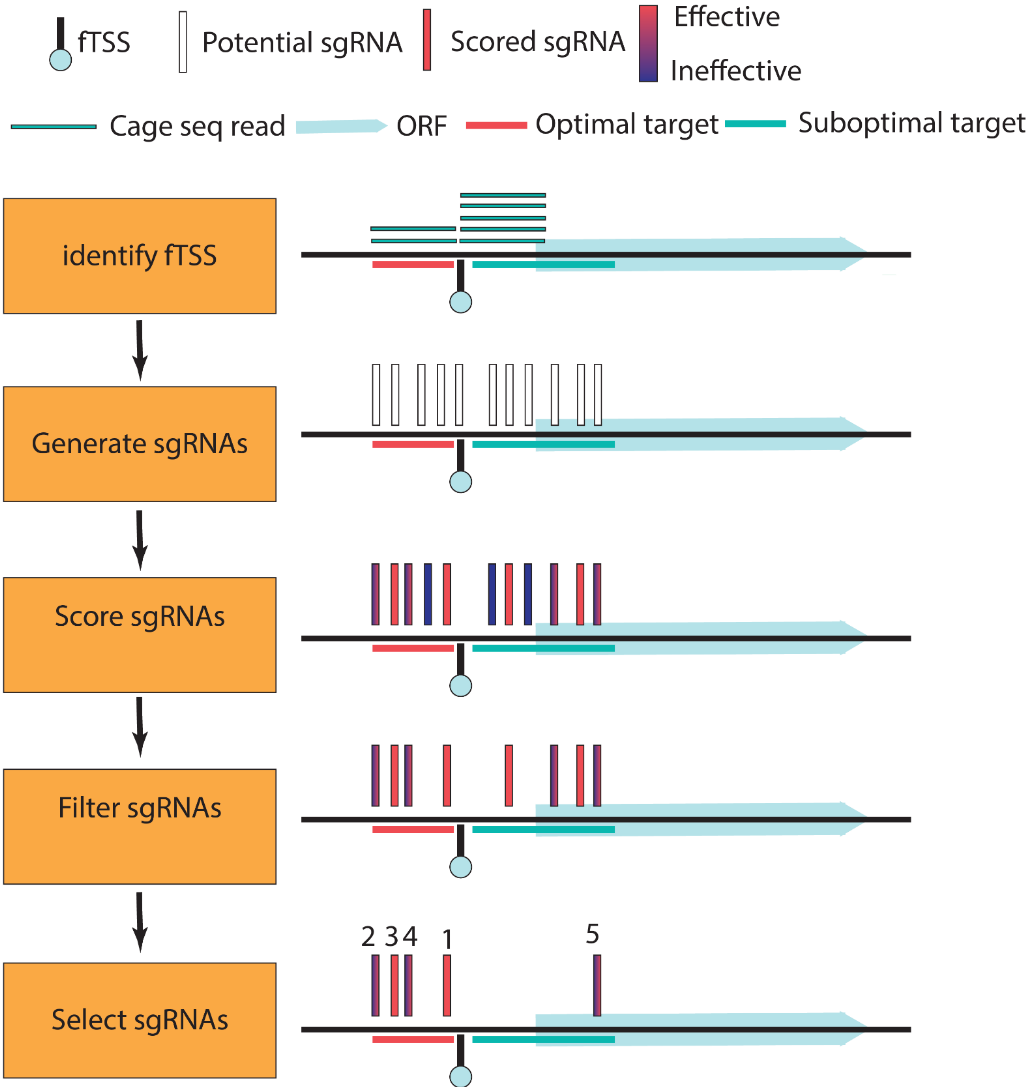

**Figure S5.** sgRNA library design algorithm. Guides are designed in an optimal region (200-0 bp upstream of the fTSS, defined by CAGE-seq) and a suboptimal region (0-300 bp downstream), filtered for off-targets, scored with the random forest model (panels **B and C**), and filtered for minimal expected depletion. Up to five guides per ORF are selected, prioritising the two most distal guides, then high-scoring guides, in the optimal region, with the suboptimal region used if fewer than five are obtained.

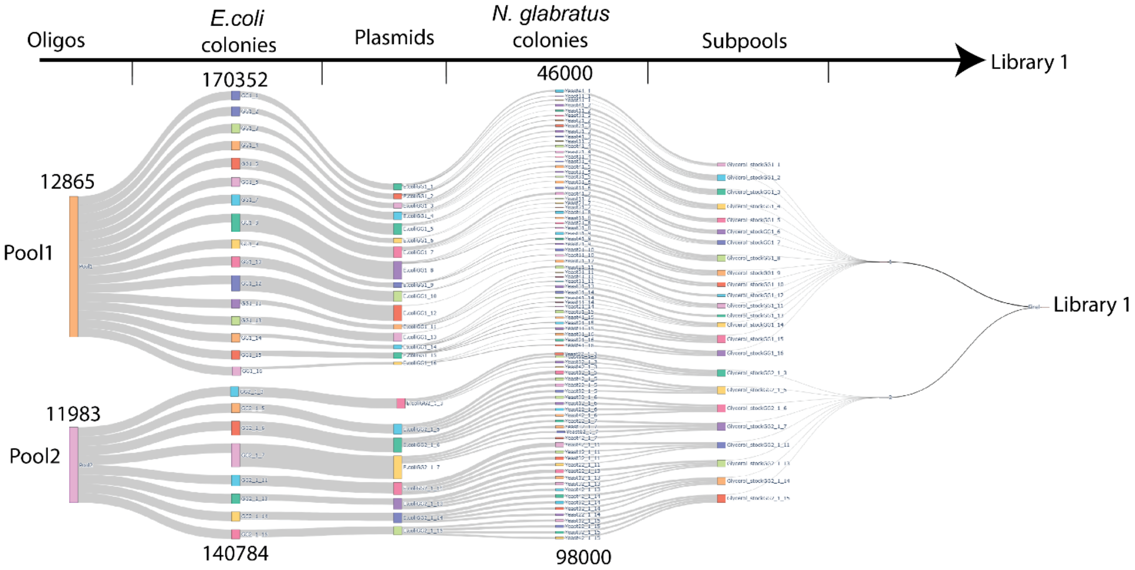

**Figure S6** Library cloning workflow with variant densities shown in a Sankey diagram. The width of each flow is proportional to the relative number of variants in the corresponding subpool at each cloning stage, as indicated above the plot. Total colony numbers for the subpools derived from each oligo pool are listed above (pool 1)and below (pool 2) the pools. *N. glabratus* colonies were harvested, pooled and stored as glycerol stocks for each subpool.

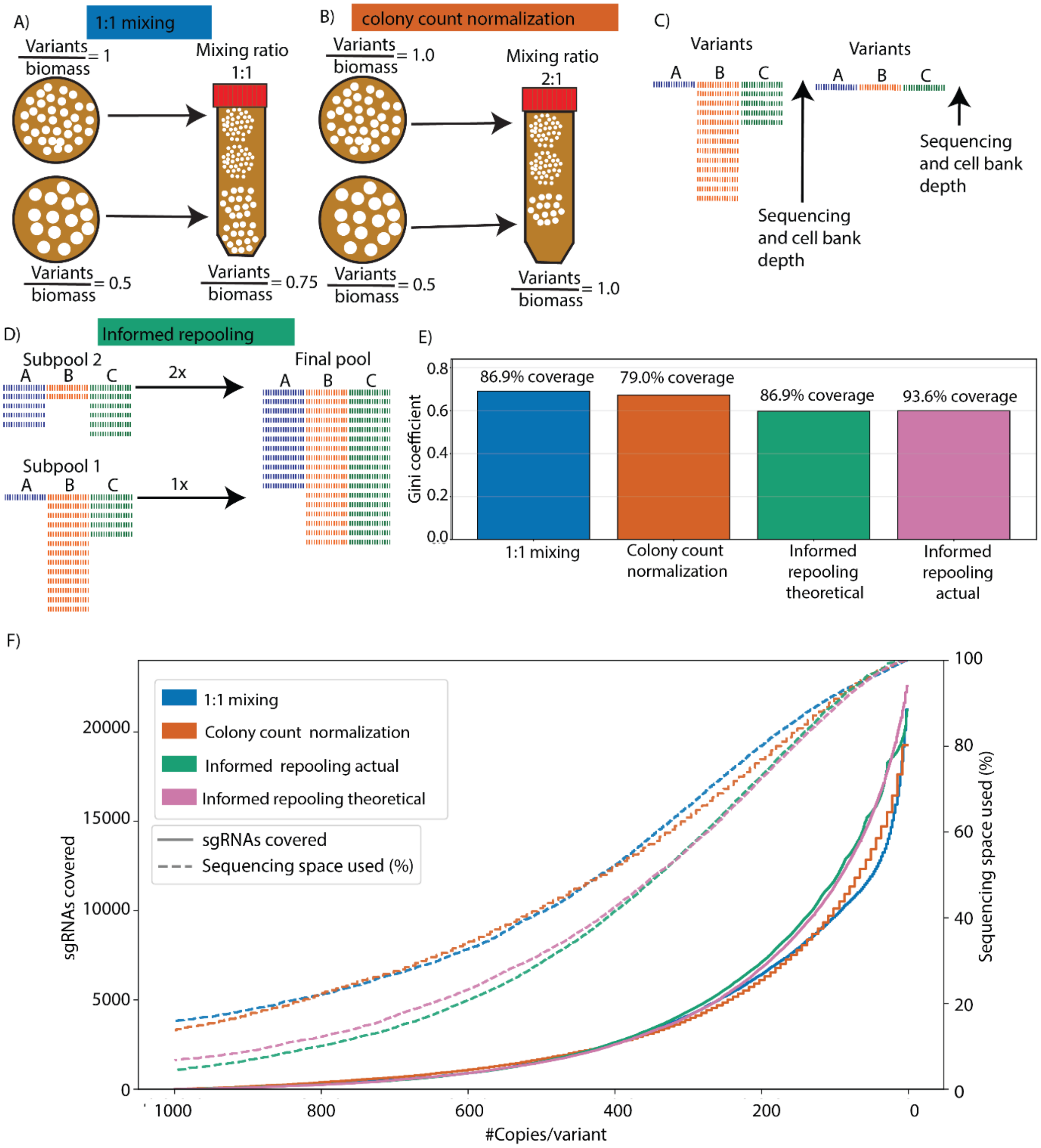

**Figure S7. A.** Overrepresented variants utilise a large proportion of sequencing and cell bank depth. As a result, higher sequencing and cell depth are required to capture all variants. **B.** Variant overrepresentation can arise in the cloning process by mixing differently sized colonies in a one-to-one ratio, as larger colonies take up a higher percentage of biomass. **C.** By counting colonies and mixing based on colony number per plate, the amount of biomass contributed by larger colonies on low colony plates can be reduced relative to smaller colonies on high colony plates. **D.** By mixing large libraries from sequenced subpools, inequalities within subpools can be offset against each other. **E.** Gini coefficient (y-axis) of libraries created through colony count normalisation and informed repooling. In silico pools for 1:1 mixing and informed repooling libraries were created from subpool sequencing data for comparison. **F.** The number of sgRNAs covered (left y-axis, line) as a percentage of sequencing space (right y-axis, dotted line) plotted against the number of copies per variant present (x-axis).

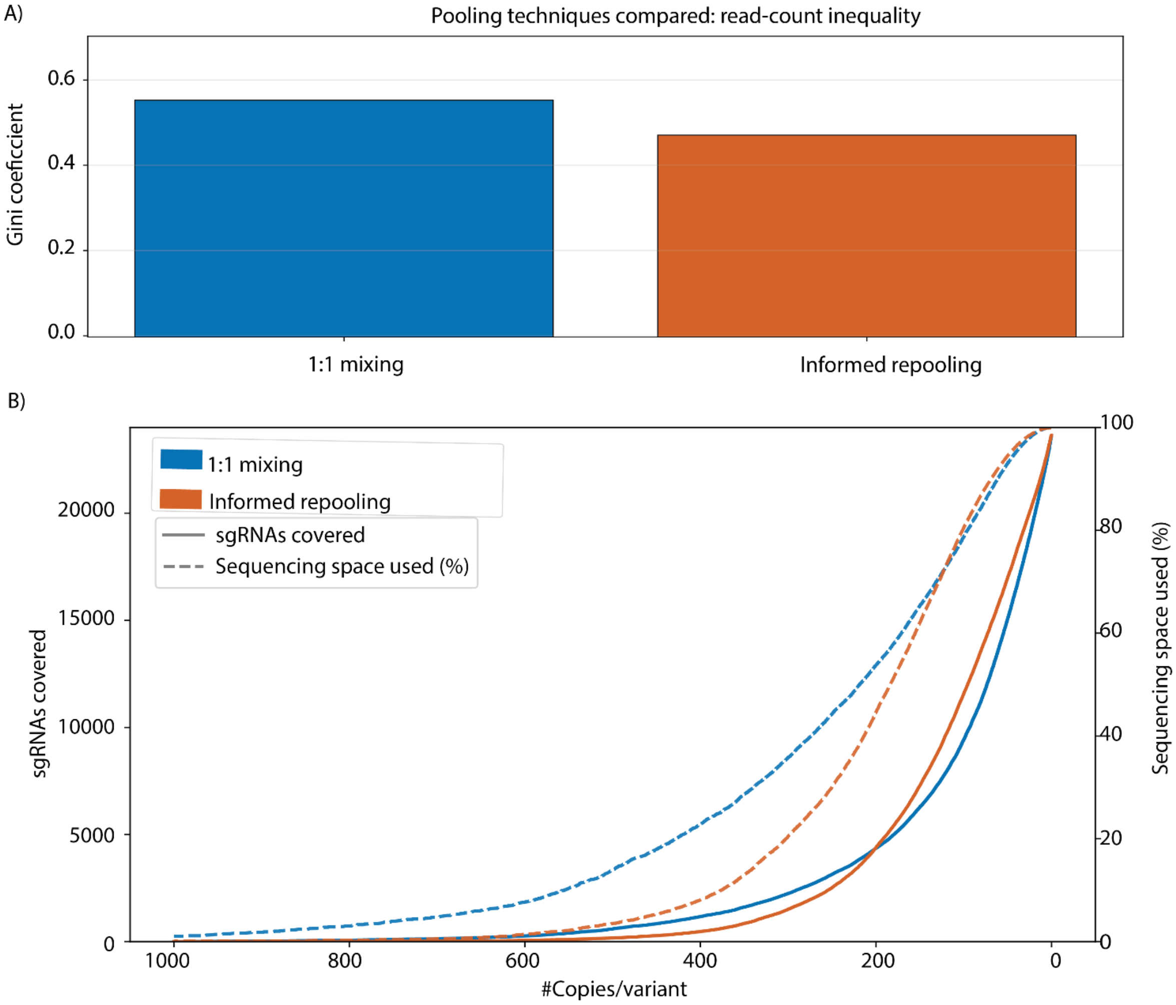

**Figure S8.** Plasmid library compositions **A.** Gini coefficient (y-axis) of simulated plasmid libraries pooled in a 1:1 ratio or informed remixing. **B.** The number of sgRNAs covered (left y-axis, line) by a percentage of sequencing space (right y-axis, dotted line) plotted against the number of copies per variant present (x-axis) for both mixing strategies.

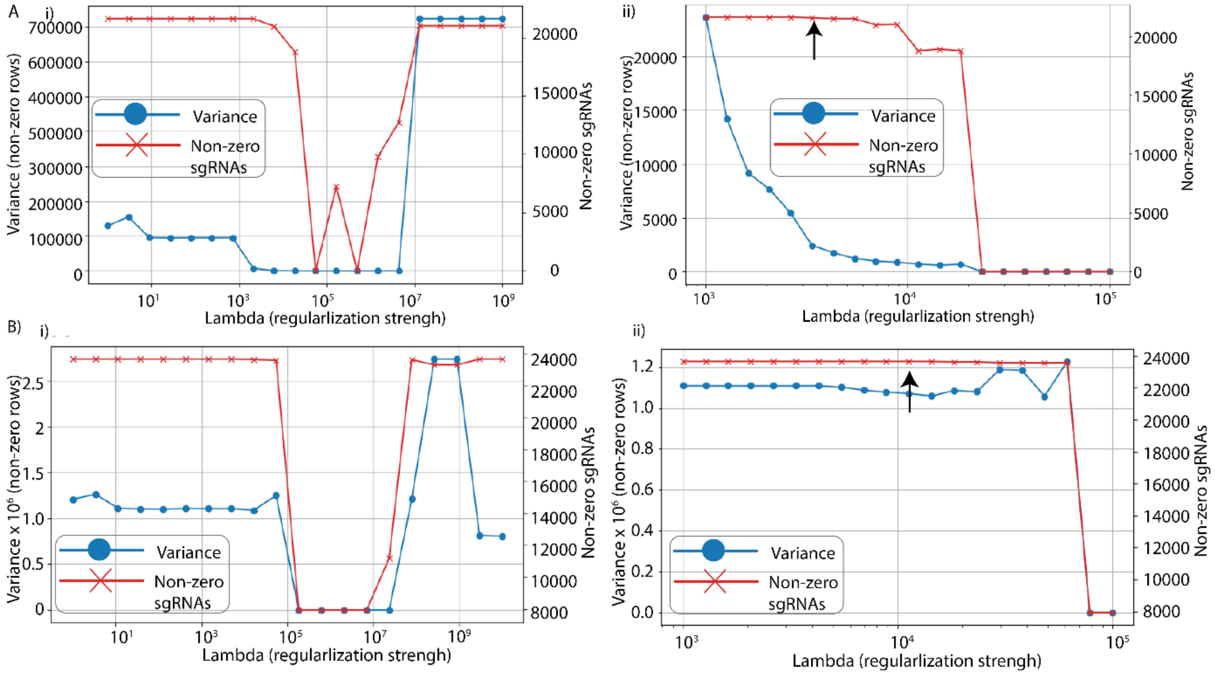

**Figure S9:** Lambda sweep of library composition solutions. Lambda values are shown on the x-axis, with the variance (left y-axis, blue line) and number of non-zero sgRNAs (right y-axis, red line) of library solutions plotted for the general (**i**) and specific (**ii**) lambda sweeps. Lambda sweeps are plotted for the yeast subpools **(A)** and plasmid stocks **(B).**

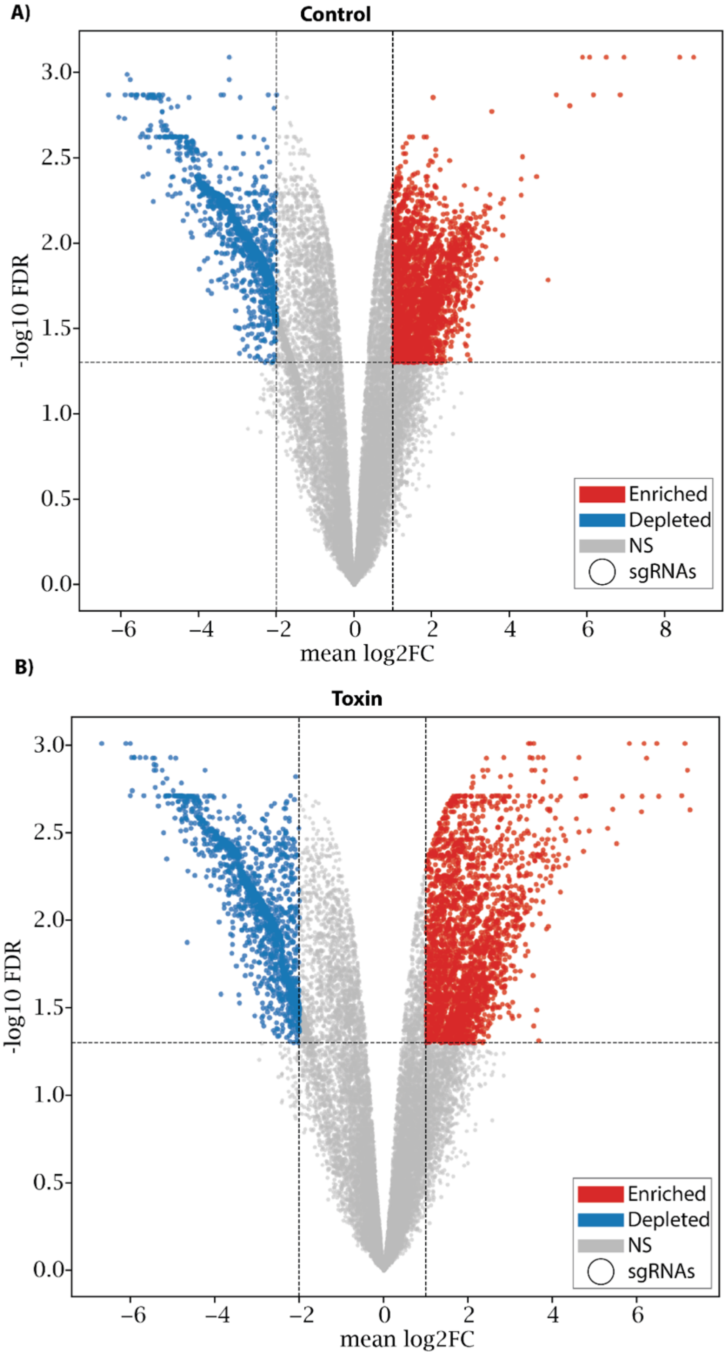

**Figure S10. Volcano plots of sgRNA fold changes from inoculum to endpoint abundance.** Each point represents an individual sgRNA. The mean $\log_2$ fold change ($\log_2$FC) is shown on the x-axis, and the $-\log_{10}$ false discovery rate (FDR), adjusted using the Benjamini–Hochberg method, is shown on the y-axis. Significantly depleted sgRNAs are shown in blue, and significantly enriched sgRNAs are shown in red. Fold changes are shown for libraries grown in **(A)** control turbidostats and **(B)** toxin-containing turbidostats.

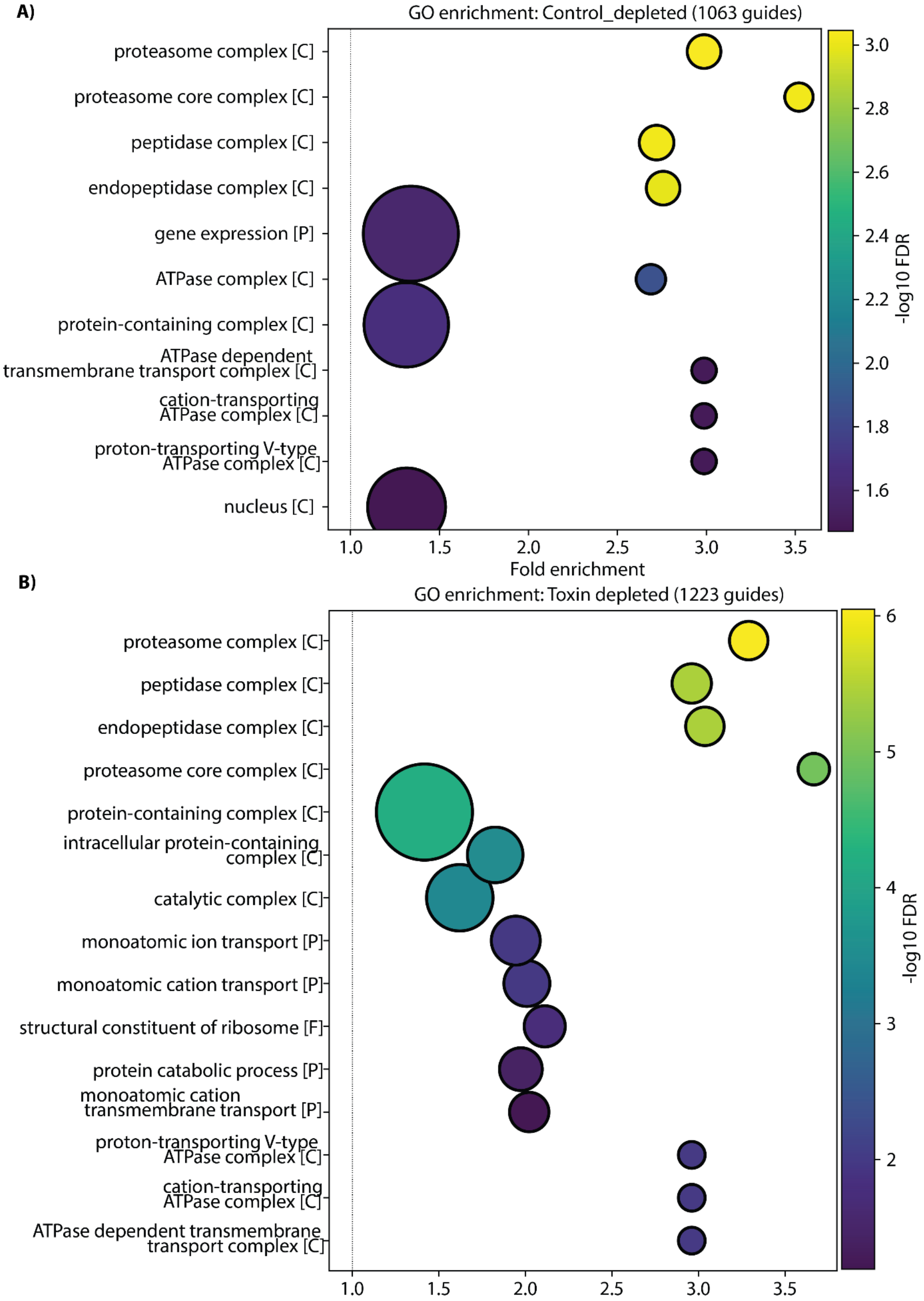

**Figure S11.** GO terms enriched among significantly depleted guides (hypergeometric test, BH-adjusted $p < 0.05$; background = all 5,168 targeted ORFs). GO terms are listed on the y-axis, with term enrichment shown on the x-axis. Multiple testing-corrected FDR is indicated by the colour of each GO term, with circle size representing the number of genes related to the GO term. GO terms are shown for libraries grown in **(A)** control turbidostats and **(B)** toxin-containing turbidostats.

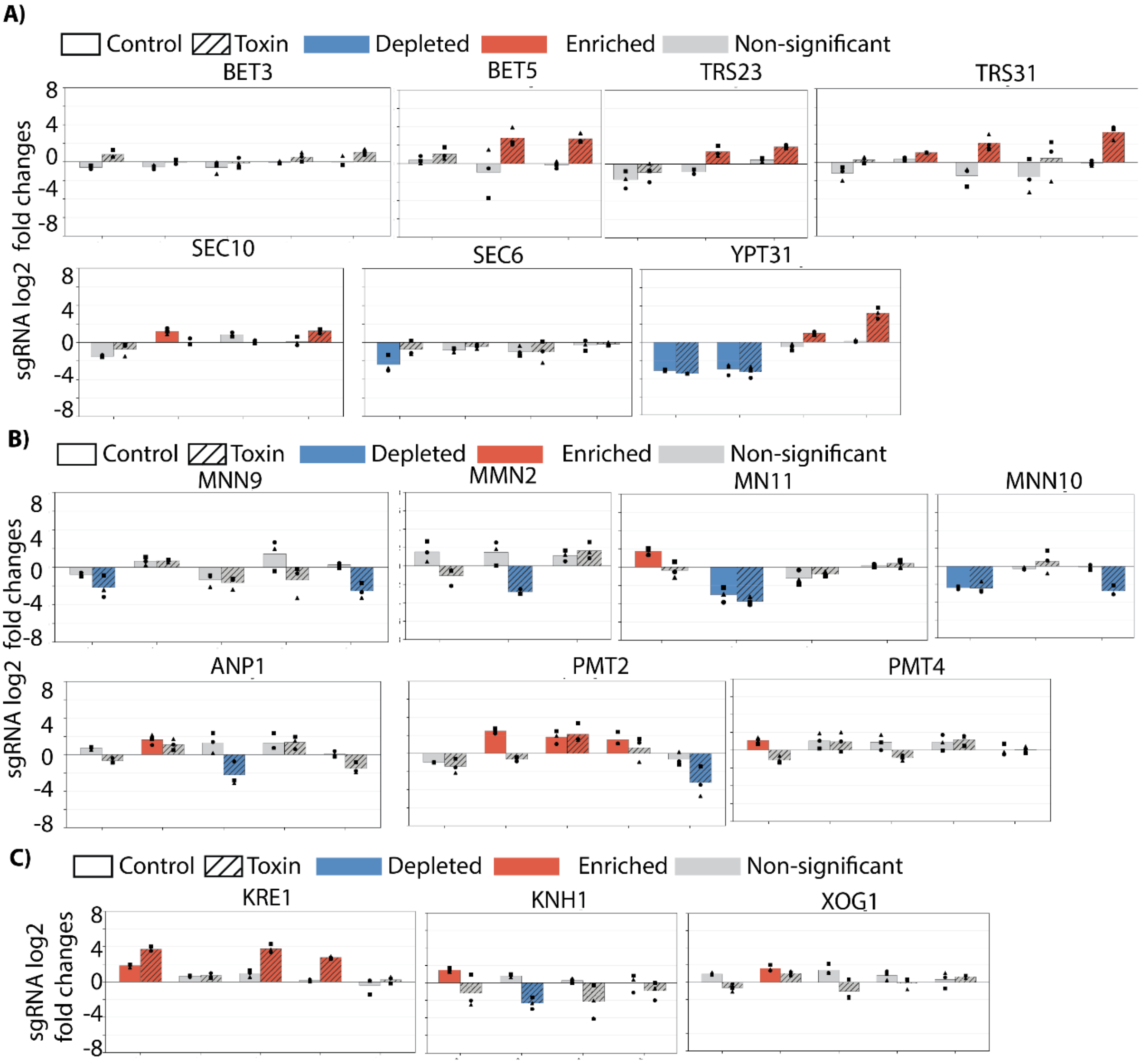

**Figure S12.** sgRNA fold changes (log2) for genes in control (open bars) and toxin (hatched bars) conditions. Each pair of bars is one sgRNA, bar height is the mean, and points show individual replicates. Bars are coloured by significance: depleted (blue), enriched (red) and non-significant (grey). (**A)** Enriched sgRNA gene plots. (**B)** Depleted sgRNAs associated with cell wall genes plots. (**C):** Genes associated with K1 fitness.

### SUPPLEMENTARY TABLES

#### Table S1. Media

| Component | Stock composition and solvent | Sterilisation | 1× SC, complete (mL per 100 mL) | 1× SC–Leu–Trp (mL per 100 mL) | 2× SC (mL per 50 mL) | Final concentration in 1× SC |
| --- | --- | --- | --- | --- | --- | --- |
| **10× YNB (SD)** | 33.5 g yeast nitrogen base without amino acids, with ammonium sulfate, in 500 mL $ddH_2O$ | Autoclave (20 min, 120 °C) | 10 | 10 | 10 | 6.7 g/L |
| **40% (w/v) glucose** | 200 g glucose, final volume 500 mL | Filter | 5 | 5 | 5 | 20 g/L (2%) |
| **20× amino acid mix (AA)** | Components listed below, in 500 mL $ddH_2O$, dissolved under light heating | Filter | 5 | 5 | 5 | See components below |
| ***Adenine sulfate*** | *0.2 g per 500 mL of 20× mix* | | | | | *20 mg/L* |
| ***Arginine HCl*** | *0.2 g* | | | | | *20 mg/L* |
| ***Aspartic acid*** | *1 g* | | | | | *100 mg/L* |
| ***Glutamic acid*** | *1 g* | | | | | *100 mg/L* |
| ***Isoleucine*** | *0.3 g* | | | | | *30 mg/L* |
| ***Lysine HCl*** | *0.3 g* | | | | | *30 mg/L* |
| ***Methionine*** | *0.2 g* | | | | | *20 mg/L* |
| ***Phenylalanine*** | *0.5 g* | | | | | *50 mg/L* |
| ***Serine*** | *4 g* | | | | | *400 mg/L* |
| ***Threonine*** | *1 g* | | | | | *100 mg/L* |
| ***Tyrosine*** | *0.3 g* | | | | | *30 mg/L* |
| ***Valine*** | *1.5 g* | | | | | *150 mg/L* |
| **1% histidine** | 2 g in 200 mL $ddH_2O$ | Autoclave | 0.2 | 0.2 | 0.2 | 20 mg/L |
| **1% tryptophan** | 2 g in 200 mL $ddH_2O$ | Autoclave | 0.2 | Omitted | 0.2 (omitted for –Trp) | 20 mg/L (omitted in –Trp medium) |
| **0.2% uracil** | 0.4 g in 200 mL $ddH_2O$ | Autoclave | 1 | 1 | 1 | 20 mg/L |

| | | | | | | |
|---|---|---|---|---|---|---|
| **1% leucine** | 2 g in 200 mL $ddH_2O$ | Autoclave | 0.9 | Omitted | 0.9 (omitted for –Leu) | 90 mg/L (omitted in –Leu medium) |
| **Sterile $ddH_2O$** | Deionised "tap" water, autoclaved | Autoclave (20 min, 120 °C) | 40 | 41.1 (replaces omitted components) | 30 (plus the volume of omitted components) | n/a |
| **4% (w/v) agar (solid medium) or $ddH_2O$ (liquid medium)** | 12 g agar in 300 mL $ddH_2O$ | Autoclave (20 min, 120 °C) | 40 | 40 | n/a | 16 g/L (1.6%) |

#### Table S3. Plasmids

| Plasmid | Benchling link |
|---|---|
| **YTK050** | https://benchling.com/s/seq-SIcTfwUUQk6L4h8afSeH?item_id=seq_s2zMTRk4&m=slm-HJT2v0yammmSsRjhbH4n |
| **pRS414** | https://benchling.com/s/seq-vrtMzNP29nwevfxrr0qO?item_id=seq_oAnuyNnU&m=slm-nzRBQaRTSIdJ3pfcOfrn |
| **sgRNA acceptor** | https://benchling.com/s/seq-j5y8v5mPyefIIY5e0mbP?item_id=seq_NtWZeDUa&m=slm-RzX7jjN4F9xOOBzBDwHl |

#### Table S4. Primers

| Primer | Sequence |
|---|---|
| **P_REV2** | CTACACGACGCTCTTCCGATCTgataacggactagccttatttt |
| **P_FWD** | AGACGTGTGCTCTTCCGATCTaaaacttcggtcaagtcatct |
| **P701** | CAAGCAGAAGACGGCATACGAGATCGAGTAATGTGACTGGAGTTCAGACGTGTGCTCTTCCGATC*T |
| **P702** | CAAGCAGAAGACGGCATACGAGATTCTCCGGAGTGACTGGAGTTCAGACGTGTGCTCTTCCGATC*T3 |
| **P703** | CAAGCAGAAGACGGCATACGAGATAATGAGCGGTGACTGGAGTTCAGACGTGTGCTCTTCCGATC*T3´ |
| **P704** | CAAGCAGAAGACGGCATACGAGATGGAATCTCGTGACTGGAGTTCAGACGTGTGCTCTTCCGATC*T3´ |
| **P707** | CAAGCAGAAGACGGCATACGAGATAGCTTCAGGTGACTGGAGTTCAGACGTGTGCTCTTCCGATC*T |
| **P708** | CAAGCAGAAGACGGCATACGAGATGCGCATTAGTGACTGGAGTTCAGACGTGTGCTCTTCCGATC*T |
| **P709** | CAAGCAGAAGACGGCATACGAGATCATAGCCGGTGACTGGAGTTCAGACGTGTGCTCTTCCGATC*T |
| **P710** | CAAGCAGAAGACGGCATACGAGATTTCGCGGAGTGACTGGAGTTCAGACGTGTGCTCTTCCGATC*T |
| **P711** | CAAGCAGAAGACGGCATACGAGATGCGCGAGAGTGACTGGAGTTCAGACGTGTGCTCTTCCGATC*T |
| **P712** | CAAGCAGAAGACGGCATACGAGATCTATCGCTGTGACTGGAGTTCAGACGTGTGCTCTTCCGATC*T |
| **P509** | 5´-AATGATACGGCGACCACCGAGATCTACACTTGCTTGCACACTCTTTCCCTACACGACGCTCTTCCGATC*T-3´ |
| **P510** | 5´-AATGATACGGCGACCACCGAGATCTACACGAGAGGTTACACTCTTTCCCTACACGACGCTCTTCCGATC*T-3´ |
| **P511** | 5´-AATGATACGGCGACCACCGAGATCTACACACCTGGTTACACTCTTTCCCTACACGACGCTCTTCCGATC*T-3´ |
| **P512** | AATGATACGGCGACCACCGAGATCTACACAAGCGGAAACACTCTTTCCCTACACGACGCTCTTCCGATC*T |

| | |
|---|---|
| **P513** | AATGATACGGCGACCACCGAGATCTACACCGGAACAAACACTCTTTCCCTACACGACGCTCTTCCGATC*T |
| **P514** | AATGATACGGCGACCACCGAGATCTACACGGTAAGCTACACTCTTTCCCTACACGACGCTCTTCCGATC*T |
| **pTv001** | CTAGGGTCTCGCTGACCTNAGGtgtgcttcagtattacattttttgcct |
| **pTv002** | CTAGGGTCTCGTGCTtatccactagacagaagtttgcgtt |

### SUPPLEMENTARY NOTES

#### Supplementary note 1

The de novo assembly genome of *N. glabratus* ATCC 2001 ΔHTL consists of 16 contigs and has an N50 value of 974kb. Each contig has an 80-120x nanopore coverage and a 90x Illumina coverage. The assembled genome shares over 99% sequence similarity with the published *N. glabratus ATCC 2001* genome (**Figure S1A**). BUSCO analysis indicated the presence of 2118 complete BUSCOs compared to the 2122 BUSCOs found in the previously published genome of *N. glabratus ATCC 2001* (**Figure S1B**). The missing BUSCOs encode the genes TRP1, LEU2, HIS3, and BUD32. For TRP1, LEU2, and HIS3, an FRT site is present between the ORFS flanking these genes in *N. glabratus ATCC 2001* (**Figure S1C**). This is due to the deletion strategy used by Schwarzmuller et al. to generate the auxotrophic strain. Alignment of the BUD32 ORF revealed its presence on chromosome F of the genome (Data not shown). ). Our assembly encodes all known ORFS in *N. glabratus ATCC 2001* except the aforementioned four missing BUSCOs.

To inform sgRNA design (**Figure S1A)**, we characterised our in-house *N. glabratus* ATCC 2001 ΔHTL isolate by *de novo* genome assembly, ATAC-seq, and re-alignment of published CAGE-seq data to determine the most frequent transcription start site (fTSS) of each ORF. The de novo assembly genome consists of 16 contigs and has an N50 value of 974kb. Each contig has an 80-120x nanopore coverage and a 90x Illumina coverage. The assembled genome shares over 99% sequence similarity with the published *N. glabratus ATCC 2001* genome (**Figure S1B**). BUSCO analysis indicated the presence of 2118 complete BUSCOs compared to the 2122 BUSCOs found in the previously published genome of *N. glabratus ATCC 2001* (**Figure S1C**). The missing BUSCOs encode the genes TRP1, LEU2, HIS3, and BUD32. The BUD32 gene was aligned to the assembly and found to be located on chromosome F (**Figure S1C**). For TRP1, LEU2, and HIS3, an FRT site is present between the ORFS flanking these genes in *N. glabratus ATCC 2001* (**Figure S1C**). Our assembly encodes all known ORFS in *N. glabratus ATCC 2001* except the aforementioned four missing BUSCOs. ATAC sequencing was used to obtain the chromatin density of our strain growing in turbidostats (**Figure S1D**).

#### Supplementary note 2

Transcription initiation of ORFS can be measured using Cap Analysis of Gene Expression sequencing (CAGE-seq), a technique in which mature RNA molecules are trapped using their $5’m^7G$ cap and subsequently reverse transcribed and sequenced. CAGE-seq reads of *N. glabratus* ATCC 2001 were obtained from Aoyama et al.[1] were mapped to the genome of *N. glabratus* ATCC 2001 taken from the Candida Genome Database. We defined the most frequent transcription start site of an ORF as the upstream base of the CAGE-seq read with the highest frequency in its proximity **(Figure S2A)**. We found that 47% of fTSSs were located in the first 50 bases upstream of the start codon and 85% in the first 500 bases (**Figure S2B**). Based on this, we used 50 bp upstream of the start codon as the default fTSS.

#### Supplementary note 3

After characterising our in-house isolate, we set out to design a genome-scale CRISPRi library. To identify factors that could guide sgRNA design, we used a previously published dataset (Smith et al. [ref]) containing fold changes of sgRNAs targeting essential genes. Because successful inhibition of an essential gene impairs growth, we used these fold changes as a proxy for sgRNA efficacy. Predictions from SSC (Spearman’s $\rho = 0.21$; **Figure S4A, i**) and the widely used Rule Set 2 algorithm (Doench et al. [ref]; $\rho = 0.12$; **Figure S4A, ii**) correlated weakly with this proxy.

To improve efficacy predictions, we trained a mixed-effects random forest (MERF) regressor on the Smith et al. dataset. The model used sequence features (including the SSC score) and chromatin state as predictors, and modelled the maximum fold change of each gene as the underlying cluster (random-effect) structure. When evaluated on held-out data, the model reached a Spearman correlation of $\rho \approx 0.38$ (**Figure S4B, i**) when cluster information was available and $\rho = 0.26$ when it was not (**Figure S4B, ii**).

Without cluster information, this is only a small improvement over the SSC score alone ($\rho = 0.21$) or the previously reported correlation with ATAC-seq density ($\rho = 0.21$) [2]. The model predictions were driven mainly by these two factors (**Figure S4C**). None of these features outperformed distance to the transcription start site ($\rho = 0.31$)[2]However, incorporating this factor did not improve predictive power. Therefore, designing sgRNAs in the -200 to 0 bp region was prioritised, using the model only as a weak filter in our design pipeline (**Figure S6)**.

#### Supplementary note 4

To determine the chromatin state of *N. glabratus* 2001 ΔHTL, we used Assay for Transposase-accessible chromatin sequencing (ATAC-Seq). During ATAC-seq, a hyperactive Tn5 transposase is loaded with sequencing adapters. The transposase inserts adapters only at accessible (non-chromatin-packed) DNA. The resulting reads indicate the accessibility of genomic regions by the relative quantity of reads mapped. To ensure ATAC-seq reads would be representative of the epigenetic organisation of our strain, we used two cultures grown in turbidostats as samples. Both replicates showed similar density patterns on both genome (**Figure S2i)** and chromosome scale (**Figure S2ii).** Normalised density was inferred from the highest read sample (Replicate 1).

#### Supplementary note 5

For each ORF, the pipeline first identifies the fTSS from CAGE-seq data **(Figure S1F)** and extracts two candidate regions relative to it. The optimal region spans 200 to 0 bp upstream of the fTSS, based on the *S. cerevisiae* and *C. albicans* CRISPRi libraries. The suboptimal region spans 0 to 300 bp downstream and was chosen based on CRISPRi studies in mammalian cells. CRISPR guides are designed for both regions and filtered to remove guides with off-target sites. The remaining guides are scored with the MERF model (**Figure S2C**) and filtered on a minimal expected depletion. The final guides are then selected to maximise both coverage of the targeted region and expected efficacy. Selection starts in the optimal region: the two most distal guides are picked first, followed by the two highest-scoring remaining guides. If four guides have been selected, the lowest-scoring remaining guide is added.

Targeting regions were identified in *N. glabratus* ATCC 2001 ΔHTL for more than 99% of the ORFs annotated in the Candida Genome Database. For 98.5% of ORFs, at least one candidate sgRNA without predicted off-targets was found, with an average of 16.6 guides per ORF. The resulting candidate pool contained 85,891 guides, of which 31% targeted the optimal region. Removing the lowest-scoring 13% of guides eliminated only 5% of the guides targeting the optimal region. After filtering and merging the candidate pool, 24,868 guides targeting 5,168 ORFs were selected. Five guides were selected for 90% of targeted ORFs, and for 40% of ORFs all guides came from the optimal region (200 to 0 bp upstream of the fTSS).

#### Supplementary note 6

After finalising the design of the sgRNAs, we set out to clone the pooled library. One of the challenges when cloning pooled libraries is preventing over/under representation of individual variants. Unevenly distributed libraries require a larger cell number to include all variants in a screen and additionally need higher sequencing depth to resolve library composition (**Figure S7A)**. The distribution of variants in a pooled library is affected by the strategy used to recover and mix transformants. After transformation of a plasmid pool, cells are left to recover on solid media or grown in liquid media. When working with libraries containing variants of different fitnesses (in our case, a non-inducible CRISPRi library), liquid media recovery results in enrichment or depletion of different variants due to fitness differences. Recovering on solid media allows transformants to form colonies corresponding to individual variants. These colonies are often not uniform in size due to fitness differences between cells and adjacent colonies inhibiting each other’s growth on crowded plates. When harvesting colonies from different plates without accounting for the differences in colony size caused by the number of transformants on a plate, the pooled variants will contain more biomass from the larger colonies on plates with low transformant numbers. This will lead to overrepresentation of the larger colony variants in the final pool and reduce the number of variants per biomass unit (**Figure S7B)**

To obtain an evenly distributed library, we used a cloning strategy that tries to tackle this problem in two ways. First, colonies were counted and resuspended in equal volumes. Resuspended colonies were then pooled based on the number of transformants on each plate, normalising volumes using the highest colony count plate. This effectively results in more material from high colony count plates being incorporated in the final pool. (**Figure S7C)** This principle was used to pool the initial library, incorporating the number of theoretical *E. coli* colonies used to generate plasmid pools for transformations. The second strategy to improve variant distribution within the library was through remixing of the plasmid and yeast subpools (**Figure S7D)**. Individual pools were sequenced, and remixing ratios were determined computationally **(S8;** equation here. Plasmid pools were mixed based on concentration and ratio, whereas yeast subpools were first grown and subsequently pooled based on OD and ratio. To compare the effect of the different methods, the Gini coefficient and pool coverage were determined for both libraries and compared to in silico-created libraries created by combining subpool sequencing information (**Figure S7E).** The initial library had a Gini coefficient of 0.672 and covered 79.0% of sgRNAs. Informed repooling reduced the Gini coefficient of the library to 0.600 and increased sgRNA coverage to 93.6%. Library distributions are plotted in **Figure S7F.** This process was repeated for the plasmid libraries **Figure S7G.**

#### Supplementary note 7

Because every subpool is unevenly distributed in its own way, mixing them at different ratios can offset their biases. To determine the mixing ratio, we treated the biases as an optimisation problem. To determine the relative mixing weights (W) for each subpool that should be incorporated in the pooled library (T), we defined the library composition as.

$$T = C \cdot w$$

Where C is a matrix with one row per sgRNA and one column for each subpool (raw counts divided by the total counts of the subpool).

Let **C** be a matrix with one row per sgRNA and one column per subpool. Each entry is the fraction of reads that the sgRNA received in that subpool (raw counts divided by the total counts of the subpool). Let **w** be a vector of mixing weights, one per subpool. The predicted representation of each sgRNA in the mixed library is

$$T = C \cdot w$$

We searched for the weights (w) that maximise the number of sgRNAs incorporated while reducing variance.

$$\text{Score}(w) = \Sigma_i \min(T_i, 1) - \lambda \cdot CV^2(T\_active)$$

- **First term (coverage):** rewards sgRNAs being present in the mix.
- **Second term (inequality penalty):** $CV^2$ is the squared coefficient of variation (variance divided by the squared mean) of $T_i$ over all sgRNAs with $T_i \neq 0$ (the "active" sgRNAs). Normalising by the squared mean makes the penalty independent of the overall scale of **w**.
- **$\lambda$:** sets the trade-off between the two terms. A larger $\lambda$ penalises uneven representation more strongly.

Each weight was bounded between 0 and a maximum weight (10). To determine the optimal **$\lambda$, we first ran a $\lambda$ sweep over a large range of variables ($10^1$-$10^9$) (Figure S8) and subsequently over a smaller range of variables specific to the sequencing sets (Figure S8).** For every $\lambda$, we saved the optimal weights, the predicted representation of every sgRNA, the number of active sgRNAs and the variance of the active sgRNAs. **We selected the solution which incorporated the maximal number of sgRNAs, leaving minimal variance. These weights were used for sequencing-informed remixing of yeast and plasmid pools.**

**Yeast subpools** $\lambda$=2.64e+03 | Active rows: 21621 | Variance (non-zero): 5446.2724

| Subpool | Weight | Subpool | Weight |
|---|---|---|---|
| **1** | 0.500 | 13 | $\approx 0$ ($9.7 \times 10^{-15}$) |
| **2** | 1.000 | 14 | 0.162 |
| **3** | 10.000 | 15 | 10.000 |

| | | | |
|---|---|---|---|
| **4** | 0.500 | 16 | 1.000 |
| **5** | 10.000 | 17 | ≈ 0 ($3.4 \times 10^{-13}$) |
| **6** | 10.000 | 18 | 3.402 |
| **7** | 10.000 | 19 | 10.000 |
| **8** | 10.000 | 20 | 1.000 |
| **9** | 0.500 | 21 | 0.838 |
| **10** | 10.000 | 22 | 0.873 |
| **11** | 10.000 | 23 | 0 |
| **12** | 10.000 | 24 | 0.232 |

The weights were used as relative mixing ratios.

#### Implementation

The optimisation was implemented in Python with SciPy (SLSQP, ftol = 1e-9, maximum 50,000 iterations). Because the objective is non-convex, each λ was optimised from many random starting points. The starting point was the column-sum-weighted guess, perturbed by uniform noise (±0.1), clipped to the bounds and rescaled. The solution with the best objective value over all starts was kept (n_starts = [N]). For every λ, we saved the optimal weights, the predicted representation of every sgRNA, the number of active sgRNAs and the variance of the active sgRNAs.

#### Choosing λ

λ was chosen in two rounds.

1. **General sweep.** We first ran a coarse sweep over λ from $10^1$ to $10^9$ [check range] to see how the number of active sgRNAs and the variance changed with λ (Figure S7[X], regularisation path).
2. **Zoomed sweep.** We then ran a finer sweep over [λ range] to estimate the best λ more precisely.

From the zoomed sweep, we selected the solution with the lowest variance that did not lose any sgRNAs, meaning the number of active sgRNAs equalled that of the unweighted mix. These weights were used as the mixing ratios for [plasmid/yeast] subpools (Figure S7D). The predicted Gini coefficient of the resulting mix was [0.59], compared with [0.69] for a 1:1 mix.
